# ComFlow: an optimal transport framework for deciphering intra- and intercellular signaling landscapes in 2D and 3D tissue systems

**DOI:** 10.64898/2026.12.18.775275

**Authors:** Manfei Bella Xie, Yuling Zhu, Yunfei Hu, Minji Kim, Yichen Henry Liu, Ji Ting Huang, Bingshan Li, Marjan Rafat, Shan Meltzer, Tae Hyun Hwang, Zixuan Cang, Yanxiang Zhao, Xin Maizie Zhou

## Abstract

Cell-cell communication (CCC) shapes tissue organization and disease progression, yet existing spatial transcriptomics (ST) methods often infer extracellular ligand-receptor interactions without accounting for the context-specific intracellular responses of recipient cells. Here we introduce ComFlow, a supervised optimal transport framework that integrates intercellular communication and intracellular signaling through global optimization. ComFlow infers receiver-specific intracellular signaling profiles by quantifying the contributions of transcription factors (TFs) and target genes (TGs) from spatial gene expression and prior signaling knowledge. These profiles directly inform intercellular communication inference while accounting for spatial constraints and competition among cells and signaling molecules. By coupling optimized communication strengths with receiver-specific intracellular signaling profiles, ComFlow resolves putative downstream regulatory responses associated with individual sender-receiver interactions. ComFlow further extends communication inference to three-dimensional tissues by integrating spatial registration with signaling inference within and across tissue sections. Across five human and mouse ST datasets, ComFlow consistently achieved greater concordance between inferred intercellular communication and intracellular signaling than four existing methods. Three-dimensional inference uncovered additional white matter-associated and extracellular matrix interactions in human cortical tissue and desmoplastic tumor-stroma signaling in breast cancer. In gastric cancer and mouse spinal cord tissues, ComFlow revealed treatment- and injury-associated remodeling of communication networks and their downstream regulatory programs, respectively. Together, ComFlow provides a unified framework for resolving spatial cellular communication and its context-specific intracellular regulatory consequences in two and three dimensions.

## Introduction

Cell-cell communication (CCC) is a fundamental biological process that coordinates cell development, tissue and organ homeostasis, and immune interactions in health and disease.^1^ Disruptions in cellular communication can lead to aberrant signaling and contribute to a wide range of diseases, including cancer, cardiovascular disorders, central nervous system diseases, and respiratory diseases.^2^ Understanding how CCC networks are organized and dysregulated in disease is therefore essential for elucidating disease mechanisms and identifying potential therapeutic targets.

CCC is typically mediated through interactions between secreted ligands and their cognate membrane receptors.^1^ Upon ligand binding, receptors initiate intracellular signaling cascades that ultimately regulate downstream gene expression and cellular behavior. Thus, a comprehensive characterization of CCC requires not only identifying ligand-receptor (LR) interactions between cells but also determining how these extracellular interactions are associated with downstream intracellular signaling responses in recipient cells.

Recent advances in spatial transcriptomics (ST) technologies and computational methods have substantially expanded our ability to characterize the molecular and cellular organization of tissues. Methods for spatial clustering, cell-type annotation, multi-section integration and alignment, gene expression imputation, and slice interpolation^3–11^ provide increasingly detailed maps of cellular identities, molecular profiles, and spatial relationships within and across tissue sections. These advances offer new opportunities to investigate CCC in its native tissue context, extending beyond individual two-dimensional sections to reconstructed three-dimensional tissue architectures. However, several fundamental challenges remain in computational inference of CCC.

First, many existing methods, including CellChat,^12^ NICHES,^13^ and COMMOT,^14^ primarily infer intercellular communication based on ligand and receptor expression. Other approaches, such as CellNEST,^15^ Spacia,^16^ and SpaTalk,^17^ incorporate varying degrees of downstream signaling or transcriptional information. However, receiver-specific intracellular signaling activity is generally not explicitly integrated into the optimization of intercellular communication strengths. This limits the ability to account for the molecular states of recipient cells during communication inference and to resolve context-specific downstream regulatory programs associated with individual sender–receiver interactions. Second, many existing approaches do not explicitly account for competition for shared ligands and receptors across cells and molecular interactions. Without jointly constraining the allocation of signaling resources, independently estimated communication strengths may not adequately reflect the availability of ligands and receptors across competing interactions. Such competition can arise at both the molecular and cellular levels. In the FANTOM5 ligand-receptor interaction database, 72% of ligands and 60% of receptors interact with multiple molecular partners,^18^ creating the potential for competition among alternative binding partners. At the cellular level, distinct cell populations can similarly compete for a limited pool of signaling molecules. For example, regulatory and effector T cells compete for interleukin-2 (*IL-2*), with heterogeneous receptor expression influencing access to and consumption of the shared cytokine.^19^ While COMMOT^14^ accounts for competition among cells and signaling molecules through collective optimal transport, the integration of such competition modeling with receiver-specific intracellular signaling remains largely unexplored. Third, most existing CCC inference approaches focus on individual two-dimensional tissue sections despite the inherently three-dimensional organization of biological tissues. Spatially proximal cells may reside within the same tissue section or across adjacent sections in a reconstructed tissue volume. Restricting communication inference to individual sections can therefore obscure signaling relationships along the tissue-depth axis and potentially alter the inferred molecular composition and spatial organization of communication networks. Together, these challenges motivate a unified computational framework that integrates intercellular communication with context-specific intracellular signaling, jointly accounts for competition for signaling resources, and incorporates three-dimensional tissue organization to resolve spatial communication networks and their associated downstream regulatory programs.

Here, we introduce ComFlow, a supervised optimal transport (sOT) framework that integrates intercellular communication and intracellular signaling to reconstruct spatially resolved cellular communication networks in two and three dimensions. ComFlow is motivated by the observation that the same LR interaction can be associated with distinct intracellular regulatory responses depending on the molecular state of the recipient cell. Prior signaling knowledge defines the potential routes through which extracellular signals propagate to downstream regulatory components, but does not specify which routes are active or how strongly individual TFs and TGs contribute to signaling in a particular cellular context. ComFlow addresses this challenge by integrating prior signaling knowledge with spatially resolved gene expression to infer receptor-associated intracellular signaling profiles at single-cell or spatial-spot resolution.

A central innovation of ComFlow is that receiver-specific intracellular signaling information directly informs intercellular communication inference rather than serving solely as a post hoc interpretation of predicted LR interactions. Through a unified global optimization framework, ComFlow integrates spatially constrained LR interactions with downstream transcriptional activity while accounting for competition among cells, ligands, and receptors.

Beyond identifying communication strengths between cells, ComFlow provides interaction-specific regulatory attribution by integrating optimized intercellular signaling strengths with receiver-specific intracellular signaling profiles. This enables the quantification of the relative contributions of downstream TFs and TGs associated with individual LR-mediated communication events. Consequently, ComFlow connects extracellular signaling from a specific sender cell to putative intracellular regulatory responses in a specific receiver cell, rather than assigning a common downstream regulatory program to all interactions involving the same LR pair. This capability enables the characterization of heterogeneous intracellular responses associated with spatial communication and the identification of candidate ligand-target regulatory relationships across cellular contexts and biological conditions.

ComFlow comprises two complementary implementations, 2DComFlow and 3DComFlow, for inferring communication within individual tissue sections and across reconstructed three-dimensional tissues, respectively. For multi-section ST datasets, ComFlow incorporates a reconstruction workflow that integrates molecular information and spatial alignment to establish a common coordinate system across tissue sections. By incorporating tissue-depth information into communication inference, 3DComFlow extends the characterization of extracellular interactions and their associated intracellular regulatory programs beyond individual tissue sections, enabling the investigation of signaling landscapes within the three-dimensional architecture of tissues.

We demonstrate the capabilities of ComFlow across diverse human and mouse ST datasets spanning distinct tissue architectures, disease contexts, and experimental conditions. At the single-cell or spatial-spot level, 2DComFlow achieves greater concordance between inferred intercellular communication and intracellular signaling than four existing methods. In human breast cancer, ComFlow prioritizes tumor-associated signaling pathways, including APOE-TREM2, and resolves their associated receiver-specific downstream regulatory programs. Three-dimensional inference reveals additional white matter-associated and extracellular matrix interactions in the human dorsolateral prefrontal cortex and desmoplastic tumor-stroma signaling in breast cancer. Furthermore, applications to longitudinal gastric cancer samples and mouse spinal cord tissues demonstrate the ability of ComFlow to characterize treatment- and injury-associated changes in both intercellular communication and downstream regulatory activity. Together, ComFlow establishes a unified computational framework that connects spatially organized extracellular communication to context-specific intracellular regulatory programs, providing a means to investigate how cellular interactions are associated with molecular responses in health and disease.

## Results

### Overview of ComFlow

The overall workflow of ComFlow is illustrated in Fig. 1. ComFlow employs a supervised optimal transport (sOT) framework to jointly infer intercellular communication and downstream intracellular signaling from ST data. The framework supports diverse experimental settings, including partially corresponding tissue sections, spatially consecutive slices, longitudinal treatment samples, and distinct biological conditions (Fig. 1a). Given a dataset comprising *n*_*s*_ spots (or cells), *n*_*l*_ ligand species, and *n*_*r*_ receptor species, ComFlow formulates CCC inference as a global optimization problem that integrates spatially constrained LR interactions with downstream intracellular signaling information (Fig. 1b):

**Figure 1.**
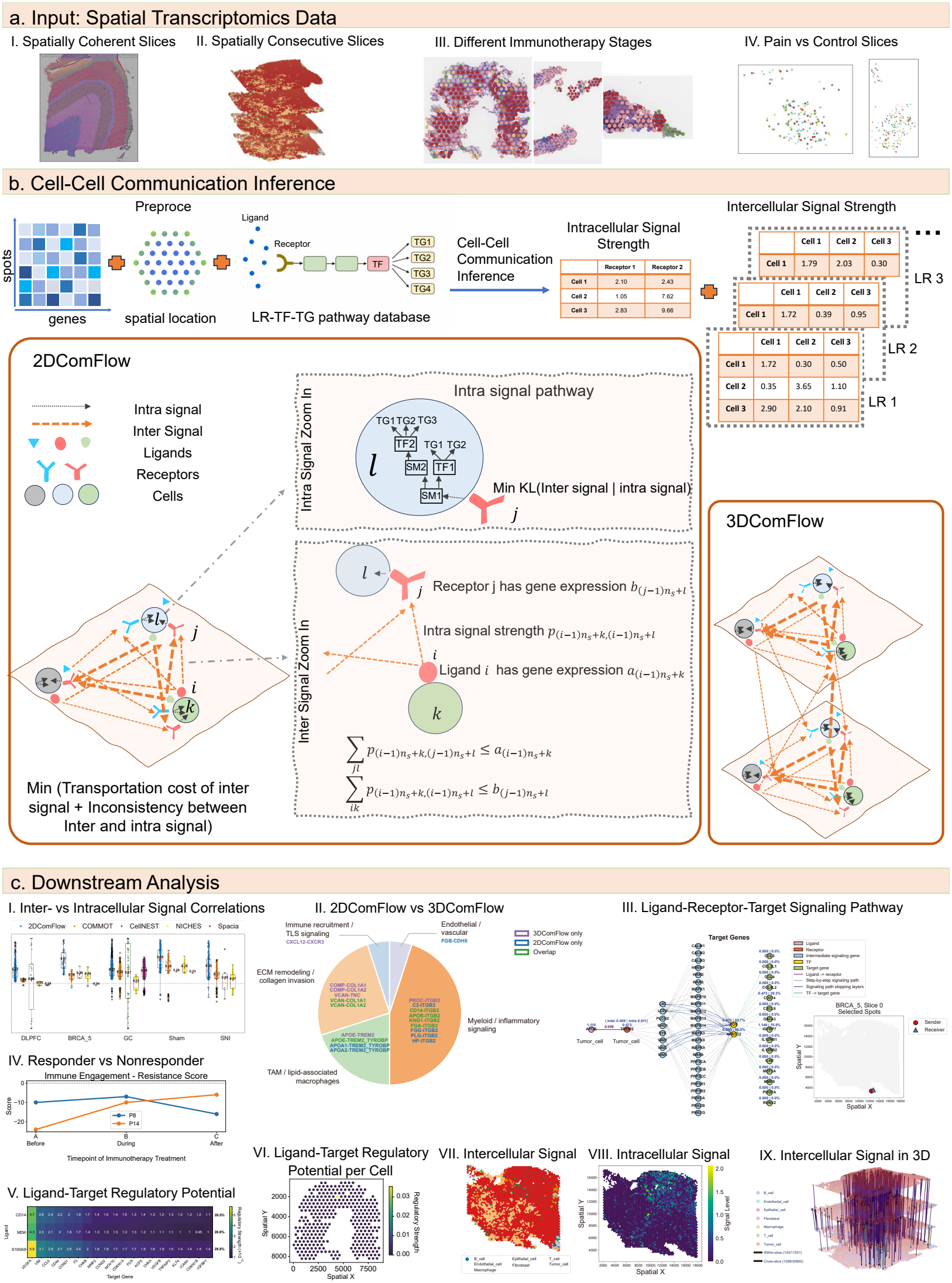
Overview of the ComFlow framework for cell-cell communication inference in two and three dimensions. **a**, Spatial transcriptomics (ST) data and experimental settings supported by ComFlow, including partially corresponding tissue sections, spatially consecutive sections, longitudinal immunotherapy samples, and injury and control conditions. **b**, Computational workflow of ComFlow. Spatial gene expression and prior signaling knowledge are integrated to identify candidate ligand-receptor (LR) interactions, transcription factors (TFs), and target genes (TGs). ComFlow incorporates receiver-specific intracellular signaling profiles into a supervised optimal transport framework that accounts for spatial constraints and competition for signaling resources. The framework infers LR-specific communication strengths between cells or spots within individual tissue sections (2DComFlow) and within and across reconstructed tissue sections (3DComFlow). **c**, Downstream analyses enabled by ComFlow: (i) benchmarking based on intercellular–intracellular signaling concordance; (ii) comparison of top-ranked LR interactions in 2D and 3D; (iii) characterization of LR-associated intracellular pathways and target-gene contributions; (iv) comparison of immune engagement-resistance scores between immunotherapy responders and nonresponders across treatment stages; (v) ligand–target regulatory potential at the target-gene level; (vi) ligand–target regulatory potential at the cell or spot level; (vii) spatial mapping of LR-specific intercellular signaling activity; (viii) spatial mapping of LR-specific intracellular signaling activity; and (ix) 3D spatial mapping of LR-specific intercellular signaling activity.

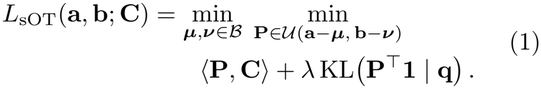

Here *U*(**a** − ***µ*, b** − ***ν***) is the feasible set of transport plans. **a** and **b** denote the expression level of ligand and receptor, respectively. **q**_*jl*_ is the intracellular signaling strength of receptor *j* in spot *l*. **C** represents the distance-related intercellular signaling cost.

The sOT objective comprises two complementary components that couple extracellular communication with intracellular signaling to determine an optimal transport plan 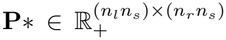. The first term minimizes the total transport cost of LR-mediated communication across spatially distributed cells or spots, subject to constraints on available signaling resources. The second term introduces intracellular signaling information through a Kullback-Leibler (KL) divergence regularizer, which penalizes deviations between the inferred communication allocation and a reference distribution derived from downstream signaling activity. By optimizing these terms jointly, ComFlow balances spatially and molecularly feasible intercellular interactions with their associated intracellular responses, rather than treating the two processes as independent inference tasks (Fig. 1b).

To construct the molecular interaction and signaling knowledge bases used by ComFlow, human LR interactions were compiled from the integrated databases of CellChat,^12^ DeepTalk,^20^ MISTy,^21^ and NICHES.^13^ Mouse LR interactions were compiled from CellChat,^12^ CellPhoneDB v4,^22^ and SpaTalk.^17^ Intracellular signaling relationships linking receptors to downstream regulatory components were obtained from SpaTalk.^17^ The framework can be applied to individual tissue sections (2DComFlow) or reconstructed three-dimensional tissue datasets (3DComFlow), allowing communication to be inferred within and across spatial sections. Further details of the mathematical formulation, optimization procedure, and model implementation are provided in the Methods.

ComFlow supports a range of complementary analyses to evaluate communication networks and characterize their downstream regulatory consequences (Fig. 1c). We first benchmarked ComFlow against four state-of-the-art CCC inference methods by evaluating the consistency between inferred intercellular communication and downstream intracellular signaling activities across datasets. We then examined the differences between two-dimensional and three-dimensional communication networks by comparing their dominant LR interactions. To investigate the intracellular consequences of specific communication events, we performed LR-target signaling pathway analysis and quantified the contributions of individual TGs to receptor-associated signaling activity. We further characterized ligand-target regulatory potential at both the target gene and cellular levels and mapped the spatial distributions of intercellular and intracellular signaling activities associated with individual LR pairs. Finally, we applied ComFlow to investigate biologically relevant differences across experimental conditions, including immune-related signaling in immunotherapy responders and nonresponders across treatment stages and differential receptor activity between pain and control tissues.

### ComFlow improves concordance between intercellular communication and intracellular signaling

To assess whether incorporating downstream intracellular signaling improves the consistency of inferred CCC, we benchmarked 2DComFlow against four existing methods: COMMOT,^14^ CellNEST,^15^ NICHES,^13^ and Spacia.^16^ These methods were selected because they support CCC inference at the individual cell-pair level. Unlike these approaches, 2DComFlow directly incorporates receiver-cell downstream signaling information into its intercellular communication inference objective, providing a basis for evaluating whether this integration yields greater agreement between inferred intercellular interactions and intracellular responses.

We evaluated the five methods using five ST datasets spanning human and mouse tissues: human dorsolateral prefrontal cortex (DLPFC),^23^ breast cancer (BRCA_5),^24^ gastric cancer (GC), and mouse spinal cord (SC)^25^ under Sham and spared nerve injury (SNI) conditions. For each dataset, we quantified the concordance between inferred intercellular communication strength and downstream intracellular signaling activity for each receptor in individual cells or spots using Spearman’s rank correlation coefficient. Across all five datasets, 2DComFlow achieved the highest average correlation among the evaluated methods, with coefficients ranging from 0.27 to 0.55, compared with 0.06 to 0.35 for the best-performing competing methods in the corresponding datasets (Fig. 2a). Notably, 2DComFlow showed marked improvements in the DLPFC (0.27 versus 0.06 for COMMOT and CellNEST) and BRCA_5 (0.51 versus 0.20 for CellNEST) datasets. In the GC dataset, the improvement was more modest (0.27 versus 0.25 for Spacia). Together, these results demonstrate consistently greater concordance between inferred intercellular communication and downstream intracellular signaling activity across diverse tissue contexts, although the magnitude of improvement varies by dataset.

**Figure 2.**
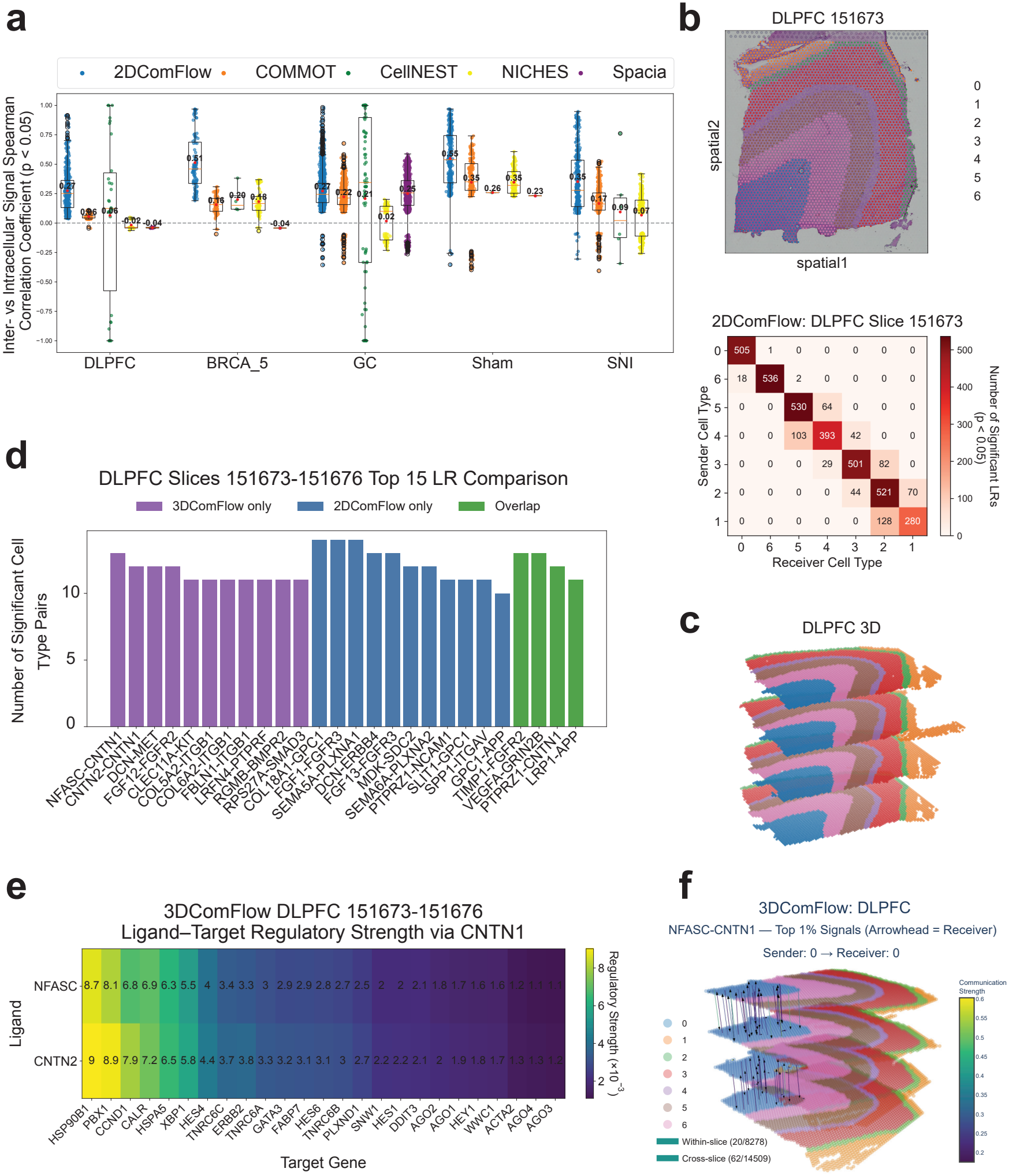
ComFlow improves concordance between intercellular and intracellular signaling and reveals additional communication patterns in the three-dimensional human cortex. **a**, Comparison of 2DComFlow with COMMOT, CellNEST, NICHES and Spacia across five datasets (DLPFC, BRCA_5, GC, Sham and SNI). Box plots show receptor-wise Spearman correlation coefficients between inferred intercellular communication and intracellular signaling activities for receptors with significant correlations (*P <* 0.05). Boxes indicate the interquartile range, center lines indicate the median, and whiskers extend to the range excluding outliers. Jittered colored points represent individual receptors. Red dots and numeric labels indicate the mean correlation coefficients. **b**, Spatial distribution of annotated cortical layers and white matter in DLPFC section 151673 (top) and the number of significant LR interactions between annotated tissue regions inferred by 2DComFlow (bottom). **c**, Three-dimensional reconstruction of four DLPFC tissue sections (151673-151676) in a common spatial coordinate system. **d**, Comparison of the top 15 LR pairs identified by 2DComFlow and 3DComFlow, ranked by the number of annotated tissue-region pairs exhibiting significant communication. **e**, Ligand-target regulatory strengths inferred by 3DComFlow for *NFASC* and *CNTN2* through their shared receptor *CNTN1* across the four DLPFC sections. **f**, Top 1% of *NFASC* –*CNTN1* interactions inferred by 3DComFlow across all four DLPFC slices. Arrows indicate communication from sender to receiver cells. For both within-slice and cross-slice interactions, the first and second values denote the number of nonzero (positive) interactions shown and the total number of interactions, respectively.

### Three-dimensional communication inference reveals white matter and extracellular matrix signaling beyond layer-specific cortical interactions

The six-layered postmortem human DLPFC sample was obtained from a neurotypical adult donor.^23^ To characterize spatial communication patterns inferred by 2DComFlow, we quantified the number of significant LR interactions between cells across pairs of spatially coherent regions. The distribution of significant LR interactions exhibited a pronounced diagonal enrichment pattern, indicating that communication occurred predominantly within individual cortical layers and between adjacent layers, consistent with the laminar organization of the DLPFC (slice 151673, Fig. 2b; slices 151674-151676, Supplementary Fig. 1).

To investigate whether incorporating tissue-depth information reveals additional communication patterns, we reconstructed the DLPFC sample in a common three-dimensional coordinate system using an integrated multi-slice alignment and spatial registration workflow (Fig. 2c; Supplementary Methods). We then applied 3DComFlow to infer LR-mediated communication across the reconstructed tissue volume, enabling interactions within and between spatially adjacent sections to be evaluated jointly.

To assess how incorporating three-dimensional tissue organization alters the molecular composition of inferred communication networks, we compared the results of four independent 2DComFlow analyses with those of a joint 3DComFlow analysis. For each approach, we ranked LR pairs by the number of annotated tissue-region pairs (cortical layers and white matter) between which they mediated significant communication and compared the 15 highest-ranked LR pairs (Fig. 2d). Both approaches identified a common set of prominent putative interactions, including *TIMP1*-*FGFR2, VEGFA*-*GRIN2B, PTPRZ1*-*CNTN1*, and *LRP1*-*APP*, involving molecules implicated in synaptic regulation, oligodendrocyte development, and neuronal protein trafficking.^26–28^ The recovery of these shared interactions suggests that core features of cortical communication are preserved across two- and three-dimensional inference.

Among the top-ranked interactions identified by 2DComFlow but not 3DComFlow were several putative LR pairs associated with neuronal communication, axon guidance, cell adhesion, and extracellular signaling, including *FGF1*-*FGFR3, SPP1*-*ITGAV, DCN*-*ERBB4, PTPRZ1*-*NCAM1, SEMA6A*-*PLXNA2, MDK*-*SDC2, COL18A1*-*GPC1, SEMA5A*-*PLXNA1, GPC1*-*APP*, and *SLIT1*-*GPC1*. In particular, FGF receptor signaling, neural cell adhesion, and semaphorin-mediated axon guidance have established roles in neural development and connectivity.^29–31^ The prominence of these interactions in the two-dimensional analysis may reflect the spatial organization of neuronal populations and their associated signaling processes within cortical layers.^23^

In contrast, the top-ranked interactions identified by 3DComFlow but not 2DComFlow included several putative LR pairs associated with axon-glia interactions and extracellular matrix organization, including *NFASC*-*CNTN1, CNTN2*-*CNTN1, COL6A2*-*ITGB1, FBLN1*-*ITGB1*, and *COL5A2*-*ITGB1*. Notably, the first two pairs involve molecules associated with paranodal and juxtaparanodal organization of myelinated axons, processes particularly relevant to white matter integrity and axon-glia adhesion.^32–34^ The latter three pairs involve extracellular matrix components and integrin-mediated adhesion, which contribute to tissue organization and extracellular signaling.^35–37^ The 3D-specific set also contained interactions with less clearly established roles in cortical communication, such as *CLEC11A*-*KIT* and *RPS27A*-*SMAD3*.

Together, these differences suggest that while 2DComFlow captures interactions associated with neuronal signaling and cortical laminar organization, 3DComFlow additionally prioritizes interactions relevant to white matter organization, axon–glia adhesion, and extracellular matrix-mediated signaling. Incorporating spatial information across tissue sections may therefore provide a more comprehensive characterization of intercellular communication within the three-dimensional architecture of the human DLPFC.

We further investigated the downstream regulatory programs associated with two axon-associated LR pairs highlighted by 3DComFlow, *NFASC*-*CNTN1* and *CNTN2*-*CNTN1* (Fig. 2e). The predicted downstream TGs by 3DComFlow included several regulators associated with endoplasmic reticulum (ER) homeostasis and protein folding, including *HSP90B1, HSPA5, CALR, XBP1*, and *DDIT3*, ^38–41^ four of which ranked among the six highest-scoring genes out of 25 predicted targets. Additional predicted targets included Notch-associated transcriptional regulators (*HES1, HES4*, and *HEY1*),^42^ together with the related HES-family regulator *HES6*, components of RNA silencing machinery (*AGO1*-4 and *TNRC6A*-C),^43^ and signaling or transcriptional regulators implicated in cellular differentiation, adhesion, migration, or developmental patterning (*PBX1, ERBB2, PLXND1*, and *WWC1*).^44–47^ These results illustrate how 3DComFlow can connect spatially inferred LR interactions with putative downstream transcriptional programs, providing additional molecular context for interpreting communication networks in reconstructed tissues.

Finally, to assess the contribution of cross-section communication to the prominence of *NFASC*-*CNTN1* in the three-dimensional analysis, we quantified inferred interactions with non-zero communication strengths. Of the 22,787 interactions identified by 3DComFlow, 14,509 (63.7%) occurred between tissue sections and 8,278 (36.3%) occurred within sections. The spatial distribution of the top 1% of interactions is shown in Fig. 2f. The predominance of cross-section interactions may partly explain why *NFASC*-*CNTN1* ranked among the top LR pairs in 3DComFlow but not in 2DComFlow, highlighting the ability of three-dimensional inference to capture communication patterns that are inaccessible to analyses restricted to individual tissue sections.

### Two-dimensional communication identifies APOE-TREM2 signaling, whereas three-dimensional inference reveals enriched desmoplastic tumor-stroma interactions in breast cancer

We next investigated LR-mediated CCC in the BRCA_5 dataset, which comprises four consecutive human breast cancer tissue sections profiled using 10x Visium ST. We first applied 2DComFlow to each section independently and compared its inferred communication networks with those obtained using COMMOT. To investigate the contribution of three-dimensional tissue organization, we subsequently compared 3DComFlow with the combined results from the four independent 2DComFlow analyses.

For each cell-type pair, we quantified the number of significant LR interactions identified by 2DComFlow in slice 0 (Fig. 3b). Among distinct cell-type pairs, epithelial-to-T-cell communication exhibited the largest number of significant LR interactions (49 pairs). To characterize the dominant signaling pathways, we ranked LR pairs according to the number of cell-type pairs in which significant communication was detected. We then compared the top 30 LR pairs identified by 2DComFlow and COMMOT across the four sections (Fig. 3c and Supplementary Fig. 2). Notably, 2DComFlow identified *APOE*-*TREM2* among the top-ranked interactions in slices 0-2, whereas COMMOT did not. Both methods recovered *APOE*-*TREM2* in slice 3 and *SPP1*-associated signaling in slice 0. These findings suggest that incorporating intracellular signaling information can alter the prioritization of biologically relevant communication pathways, particularly those associated with the tumor immune microenvironment.

**Figure 3.**
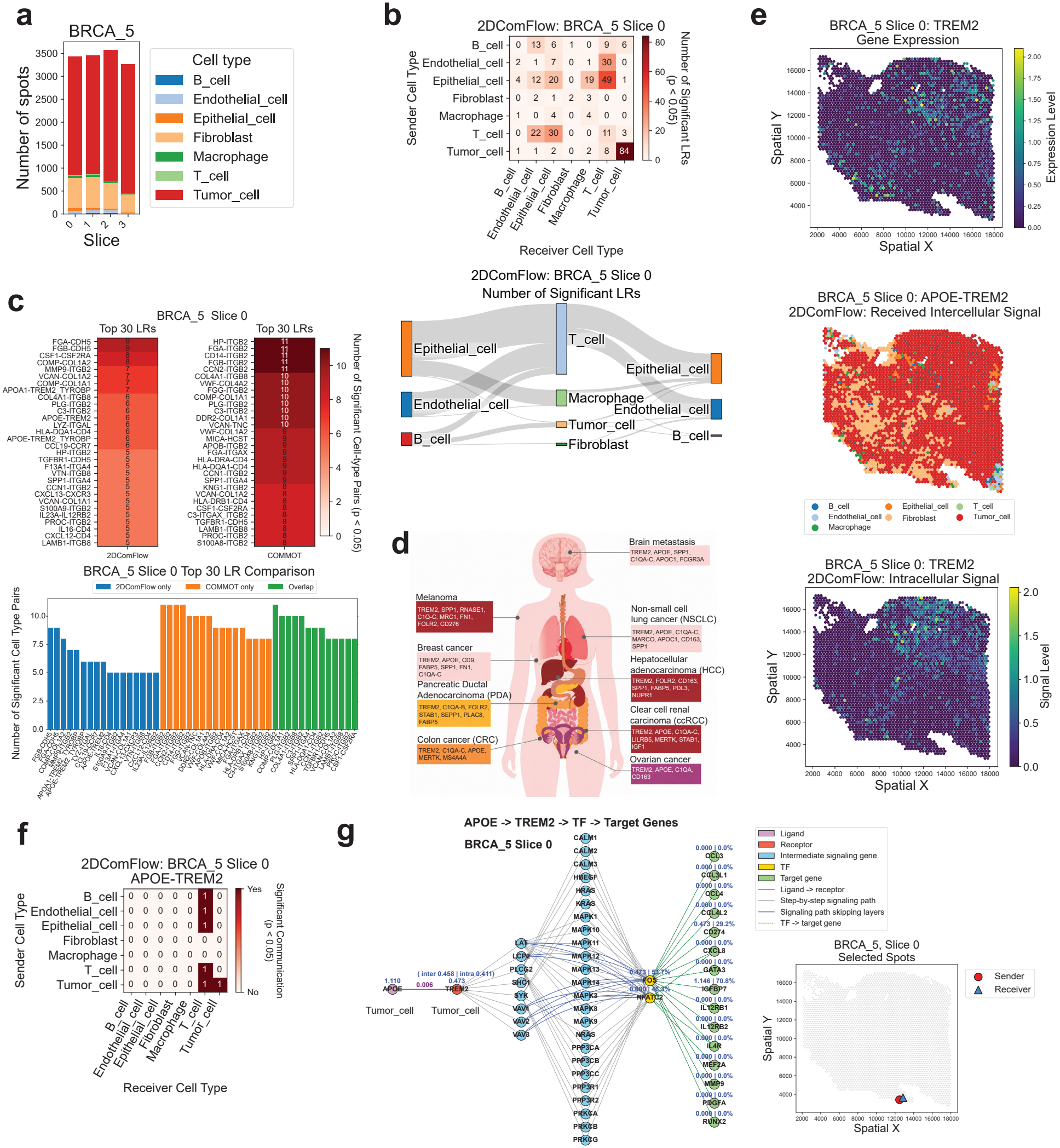
2DComFlow identifies APOE-TREM2 communication and its associated intracellular regulatory programs in human breast cancer. **a**, Distribution of spatial spots by annotated cell type. **b**, Number of significant LR interactions between cell-type pairs inferred by 2DComFlow. **c**, Top 30 LR pairs ranked by the number of cell-type pairs exhibiting significant communication (left) and comparison of the top-ranked LR pairs identified by 2DComFlow and COMMOT (right). **d**, Pan-cancer gene-signature map highlighting tumor-associated myeloid markers.^48^ **e**, Spatial distributions of *TREM2* expression (left), received *APOE*-*TREM2* intercellular communication strength (middle), and *TREM2*-associated intracellular signaling activity (right). **f**, Significant *APOE*-*TREM2* communication between cell-type pairs inferred by 2DComFlow. **g**, Putative intracellular signaling network associated with *APOE*-*TREM2* communication between a selected sender-receiver spot pair. The edge connecting *APOE* and *TREM2* indicates the inferred intercellular communication strength. Values associated with the ligand and receptor indicate gene expression, and the two signaling values for *TREM2* indicate received intercellular communication strength (left) and intracellular signaling activity (right). For each transcription factor (TF) and target gene (TG), the values indicate gene expression (left) and relative contribution to *TREM2*-associated intracellular signaling activity (right).

To assess the biological relevance of these interactions, we compared the identified signaling molecules with a published pan-cancer gene-signature atlas spanning multiple tumor types, including breast cancer.^24^ *APOE, TREM2*, and *SPP1* are prominent markers of tumor-associated myeloid populations across several cancer types, including breast cancer (Fig. 3d).^48^ In particular, *SPP1* has been associated with tumor progression, immunosuppressive microenvironments, and poor prognosis in breast cancer.^49–51^ Although *APOE*-*TREM2* signaling was initially characterized primarily in neurodegenerative diseases, recent studies have implicated this axis in lipid-associated tumor-associated macrophages (TAMs), where TREM2-expressing macrophage populations have been associated with immunosuppressive phenotypes, tumor progression, and adverse clinical outcomes.^52–55^ Thus, the recovery of *APOE*-*TREM2* signaling by 2DComFlow is consistent with established tumor-associated myeloid programs and supports the biological relevance of the inferred communication network.

We next examined the spatial organization of *APOE*-*TREM2* signaling in slice 0. The spatial distributions of *TREM2* expression, received *APOE*-*TREM2* intercellular communication strength, and *TREM2*-associated intracellular signaling activity are shown in Fig. 3e. Regions exhibiting elevated received *APOE*-*TREM2* communication generally coincided with regions of *TREM2* expression and intracellular signaling activity. This spatial correspondence illustrates the consistency between the extracellular communication and intracellular regulatory components inferred by ComFlow, although these quantities are not independent because intracellular signaling information contributes directly to the optimization objective.

We further examined the cell-type pairs exhibiting significant *APOE*-*TREM2* communication (Fig. 3f and Supplementary Fig. 3). Unexpectedly, significant tumor-to-tumor interactions were identified in all four sections, whereas previous studies have predominantly associated *APOE*-*TREM2* signaling with myeloid populations, including macrophages and microglia. To investigate this apparent discrepancy, we examined the molecular characteristics and cellular composition of the receiver populations. *TREM2* was the highest-ranked marker gene among receiver populations exhibiting significant *APOE*-*TREM2* communication across all four sections (Supplementary Fig. 3).

Importantly, the BRCA_5 dataset was generated using 10x Visium, in which each spatial spot captures transcripts from multiple cells. Consequently, interactions assigned to tumor-associated spots do not necessarily represent direct communication between malignant cells. To further investigate the cellular composition underlying these predictions, we performed cell-type deconvolution of significant sender and receiver spots. All sender and receiver spots involved in significant *APOE*-*TREM2* interactions contained an inferred macrophage component (Supplementary Fig. 4a,c). For example, in slice 0, macrophages accounted for 0.4-37.1% of the cellular composition of significant sender spots, with an average proportion of 8.1%. Furthermore, significant sender spots exhibited significantly higher *APOE* expression than the remaining spots, whereas significant receiver spots exhibited significantly higher *TREM2* expression (Supplementary Fig. 4b,d). Together, these findings suggest that the apparent tumor-to-tumor *APOE*-*TREM2* interactions may reflect macrophage-associated signaling within mixed-cell spatial spots, rather than direct communication exclusively between malignant cells. This interpretation is consistent with the established involvement of TREM2-expressing TAMs in tumor-associated lipid metabolism and immune regulation.

To investigate the downstream regulatory programs associated with *APOE*-*TREM2* communication, we selected a pair of tumor-associated spatial spots exhibiting positive inferred *APOE*-*TREM2* signaling and reconstructed the corresponding intracellular signaling network (Fig. 3g). In the selected receiver spot, only two downstream TGs contributed non-zero activity to the inferred TREM2-associated intracellular signaling program: *CD274* (29.2%) and *IGFBP7* (70.8%). *CD274* encodes the immune checkpoint ligand PD-L1,^56^ whereas *IGFBP7* has been implicated in extracellular signaling and tissue remodeling.^57^ The predicted regulatory profile therefore links *APOE*-*TREM2* communication to molecular processes potentially involved in immune regulation and tumor microenvironment remodeling. Importantly, these percentages represent model-derived contributions to intracellular signaling activity rather than experimentally established regulatory effects. This analysis illustrates a distinguishing capability of ComFlow: connecting individual extracellular LR interactions to receiver-specific downstream transcriptional programs at spatial-spot resolution.

Having characterized communication within individual sections, we next examined the consistency of inferred interactions across the four BRCA_5 slices. For each section, we selected the top 30 LR pairs ranked by the number of cell-type pairs exhibiting significant communication and calculated pairwise Jaccard similarities between sections. The mean pairwise Jaccard similarity, excluding self-comparisons, was 0.349 (Fig. 4a), indicating substantial variation in the composition of top-ranked LR interactions across sections. This heterogeneity suggests that analyses restricted to individual tissue sections may provide an incomplete representation of communication patterns across the sampled tissue volume.

**Figure 4.**
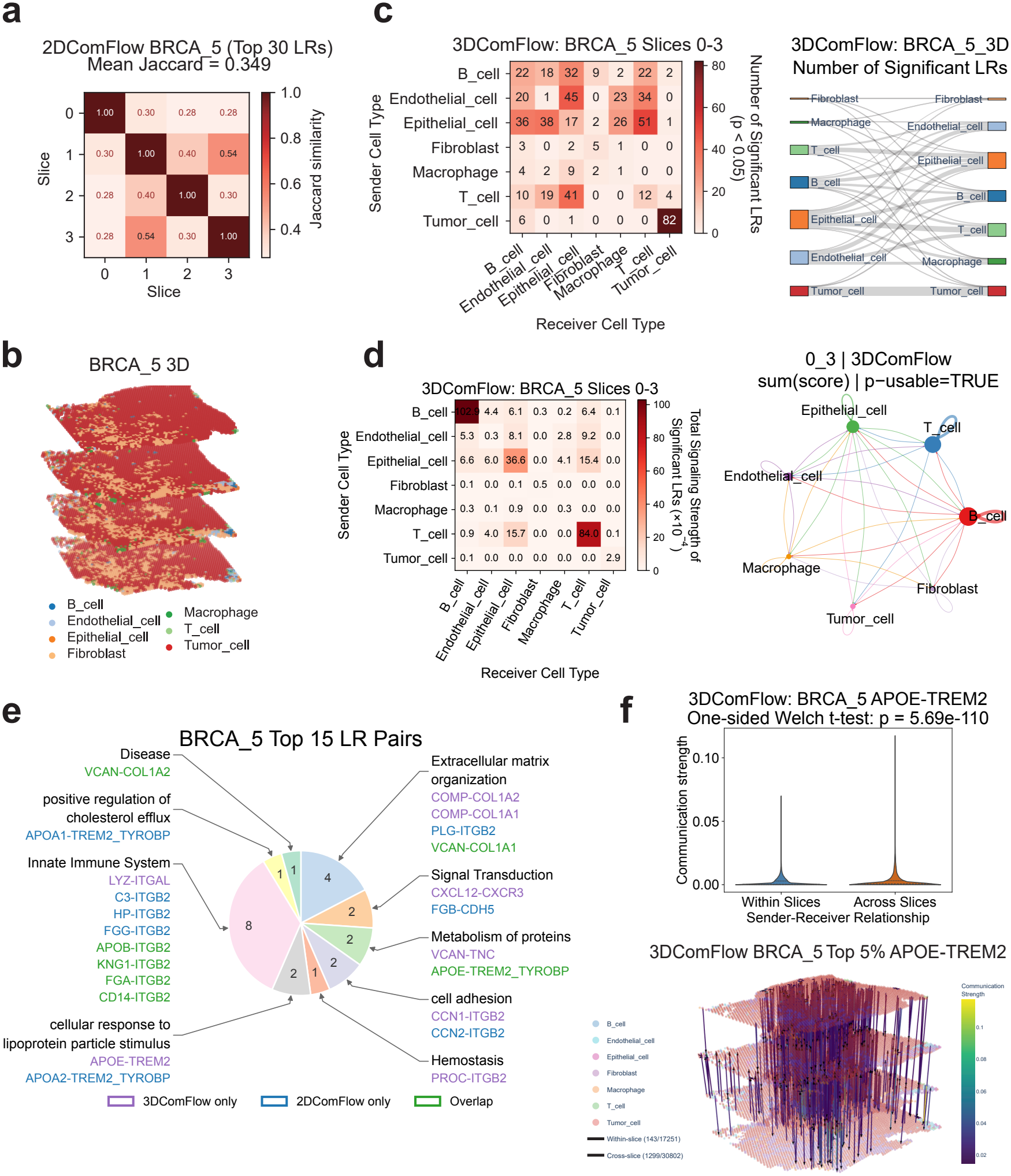
3DComFlow reveals additional extracellular matrix and tumor-stroma communication patterns in human breast cancer. **a**, Pairwise Jaccard similarity of the top 30 LR pairs identified by 2DComFlow across four tissue sections, ranked by the number of cell-type pairs exhibiting significant communication. The mean Jaccard similarity excludes self-comparisons. **b**, Three-dimensional reconstruction of four BRCA_5 tissue sections (0-3) in a common spatial coordinate system. **c**, Number of significant LR interactions between cell-type pairs inferred by 3DComFlow. **d**, Cumulative intercellular communication strength of significant LR interactions between cell-type pairs inferred by 3DComFlow. **e**, Comparison of the top 15 LR pairs from four independent 2DComFlow analyses and a joint 3DComFlow analysis, ranked by the number of cell-type pairs exhibiting significant communication. **f**, Top, one-sided Welch’s *t*-test testing whether the mean communication strength of positive *APOE–TREM2* interactions inferred by 3DComFlow is higher across slices than within slices. Bottom, top 5% of *APOE–TREM2* interactions inferred by 3DComFlow across all four slices of BRCA_5, with arrows indicating communication from sender to receiver cells. For both within-slice and cross-slice interactions, the first and second values denote the number of nonzero (positive) interactions shown and the total number of interactions, respectively.

To investigate whether incorporating spatial information along the third dimension reveals additional communication patterns, we reconstructed the four consecutive BRCA_5 sections in a common three-dimensional coordinate system using a multi-slice alignment and spatial registration workflow (Fig. 4b). We then applied 3DComFlow to infer LR-mediated communication jointly across the reconstructed tissue volume, enabling candidate interactions within and between spatially adjacent sections to be evaluated in a unified framework. For each cell-type pair, we quantified both the number of significant LR interactions (Fig. 4c) and their cumulative inferred communication strength (Fig. 4d).

Tumor-to-tumor communication exhibited the largest number of significant LR interactions (82 pairs), followed by epithelial-to-T-cell communication (52 pairs). In contrast, the highest cumulative communication strengths were observed for B-cell-to-B-cell interactions (102.9) and T-cell-to-T-cell interactions (84.0). This discrepancy indicates that the diversity of significant LR interactions does not necessarily correspond to the magnitude of aggregate communication strength. The predominance of tumor-associated spots in the BRCA_5 tissue may partly contribute to the large number of tumor-to-tumor interactions, whereas the elevated cumulative strengths among immune cell populations suggest substantial inferred signaling within these compartments. These findings highlight the complementary information provided by interaction counts and cumulative communication strengths when characterizing tissue-level communication networks.

We next compared the molecular composition of the communication networks inferred from the combined four-slice 2DComFlow analyses and the integrated 3DComFlow analysis. For each approach, LR pairs were ranked according to the number of cell-type pairs in which they were significant, and the top 15 interactions were compared (Fig. 4e). Notably, the 3DComFlow-specific interactions were characterized by a prominent extracellular matrix and stromal-remodeling signature. In particular, *COMP*-*COL1A1* and *COMP*-*COL1A2* were annotated to extracellular matrix organization, while *VCAN*-*TNC* connected two major components of the tumor-associated stromal matrix. This pattern is consistent with the extensive remodeling of the extracellular matrix observed in breast cancer: *COMP* is expressed in the breast tumor stroma and has been implicated in collagen organization and breast cancer progression,^58, 59^ whereas versican and tenascin-C accumulate in the peritumoral and invasive stroma of human breast cancers and are associated with tumor invasion and disease progression.^60–63^ Thus, the 3DComFlow-specific interactions preferentially emphasize the structural and stromal-remodeling components of the breast tumor microenvironment. Their increased prominence in the three-dimensional analysis suggests that incorporating tissue-depth information can reveal additional tumor-stroma-associated communication patterns that are less prominent in independent two-dimensional analyses. 3DComFlow also contained immune-associated interactions, including *APOE*-*TREM2*, indicating that its method-specific predictions were not restricted to stromal signaling. The number of nonzero cross-slice *APOE*–*TREM2* interactions was 30,892, approximately 1.8-fold higher than the 17,251 within-slice interactions. A one-sided Welch’s *t*-test further showed that positive cross-slice interactions had significantly higher mean communication strength than within-slice interactions (*P* = 5.69 × 10^*−*110^). This enrichment may explain why *APOE*-*TREM2* ranked among the top 15 LR pairs in the 3D CCC analysis but not in the corresponding 2D analysis (Fig. 4f).

In contrast, a prominent feature of the 2DComFlow-specific interactions was their recurrent convergence on *ITGB2*, including *C3*-*ITGB2, CCN2*-*ITGB2, HP*-*ITGB2, FGG*-*ITGB2*, and *PLG*-*ITGB2. ITGB2*, which encodes the leukocyte integrin subunit CD18, participates in *β*_2_-integrin complexes that regulate leukocyte adhesion, trafficking, and immune-cell interactions (Fig. 4e). In human breast cancer, elevated expression of *ITGB2* and other leukocyte integrins has been associated with increased immune-cell infiltration and immune-activation signatures.^64^ Thus, 2DComFlow preferentially recovered an *ITGB2*-centered interaction program, suggesting greater sensitivity to leukocyte adhesion and immune-cell communication within the breast tumor microenvironment. Thus, whereas the two-dimensional analyses show a stronger convergence toward *ITGB2*-associated leukocyte adhesion and immune communication, the three-dimensional analysis preferentially emphasizes structural extracellular matrix and stromal-remodeling interactions.

Together, these findings demonstrate the complementary biological information obtained by integrating intracellular signaling constraints with three-dimensional spatial organization. Within individual tissue sections, 2DComFlow recovered established tumor-associated signaling pathways, particularly *APOE*-*TREM2*, and linked inferred extracellular communication to receiver-specific downstream regulatory programs. Three-dimensional reconstruction further revealed prominent extracellular matrix-associated communication involving collagen, versican, tenascin-C, and COMP, consistent with the stromal remodeling characteristic of breast cancer. Although these computational predictions require experimental validation to establish direct molecular interactions and causal regulatory effects, the results illustrate how ComFlow can connect candidate intercellular communication with intracellular regulatory activity while extending communication inference across the three-dimensional architecture of complex tumor tissues.

### Longitudinal analysis of cell-cell communication reveals distinct signaling dynamics associated with nivolumab response in gastric cancer

To investigate how immune checkpoint blockade is associated with changes in the tumor microenvironment, we applied 2DComFlow to longitudinal ST data from three patients with gastric cancer treated with nivolumab. Tumor samples were collected before (A), during (B), and after (C) treatment (Fig. 5a). Patients P8 and P11 were classified as non-responders, whereas P14 exhibited a clinical response. This dataset enabled us to characterize patient-specific changes in intercellular communication and their associated intracellular regulatory programs across treatment stages.

**Figure 5.**
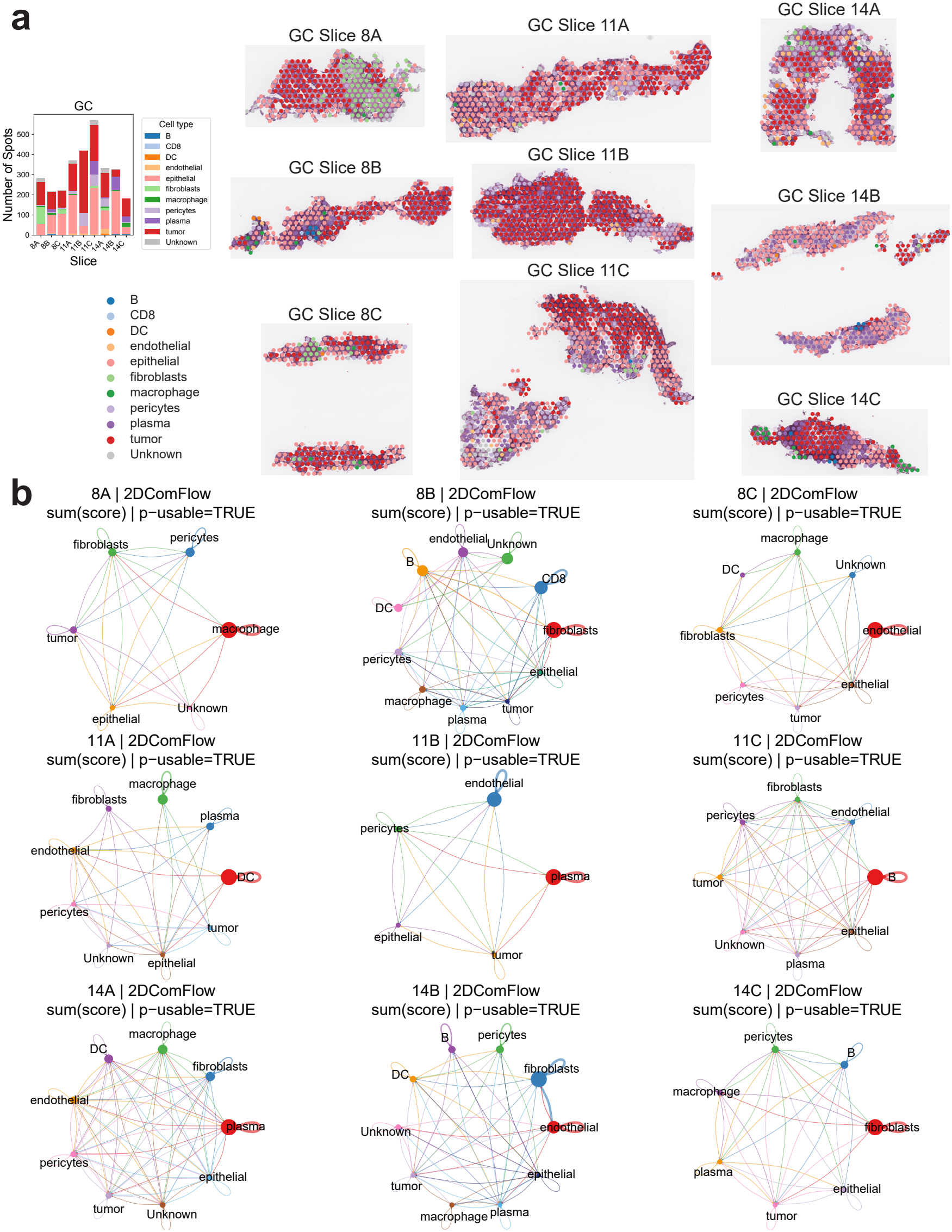
Cell-cell communication networks vary across patients and immunotherapy stages in gastric cancer. **a**, Cell-type composition of spatial spots (stacked bar plots) and spatial distribution of annotated cell types in tissue sections from two immunotherapy nonresponders (P8 and P11) and one responder (P14). A, B, and C denote samples collected before, during, and after nivolumab treatment, respectively. **b**, Cumulative intercellular communication strength of significant LR interactions between cell-type pairs inferred by 2DComFlow for each patient across the three treatment stages.

We first examined global communication patterns by calculating the cumulative communication strength of significant LR interactions (*P <* 0.05) between each pair of cell types. The resulting networks revealed substantial differences in communication strength and connectivity across patients and treatment stages (Fig. 5b), indicating heterogeneous remodeling of the inferred communication landscape during immunotherapy.

To characterize the temporal dynamics of CCC, we classified significant LR interactions according to their occurrence before, during, and after treatment (Fig. 6a). In the two non-responders, P8 and P11, interactions detected exclusively during treatment predominated, with approximately 2,100 and 1,800 treatment-specific interactions, respectively. In contrast, P14 exhibited the largest number of post-treatment-specific interactions (approximately 1,900), together with approximately 1,400 interactions shared between the during- and post-treatment samples. Although P11 also retained numerous interactions across these stages, the accumulation of post-treatment-specific interactions was more pronounced in P14. These results suggest that the non-responders exhibited predominantly transient changes in inferred communication, whereas the responder showed more persistent remodeling of the communication network after treatment.

**Figure 6.**
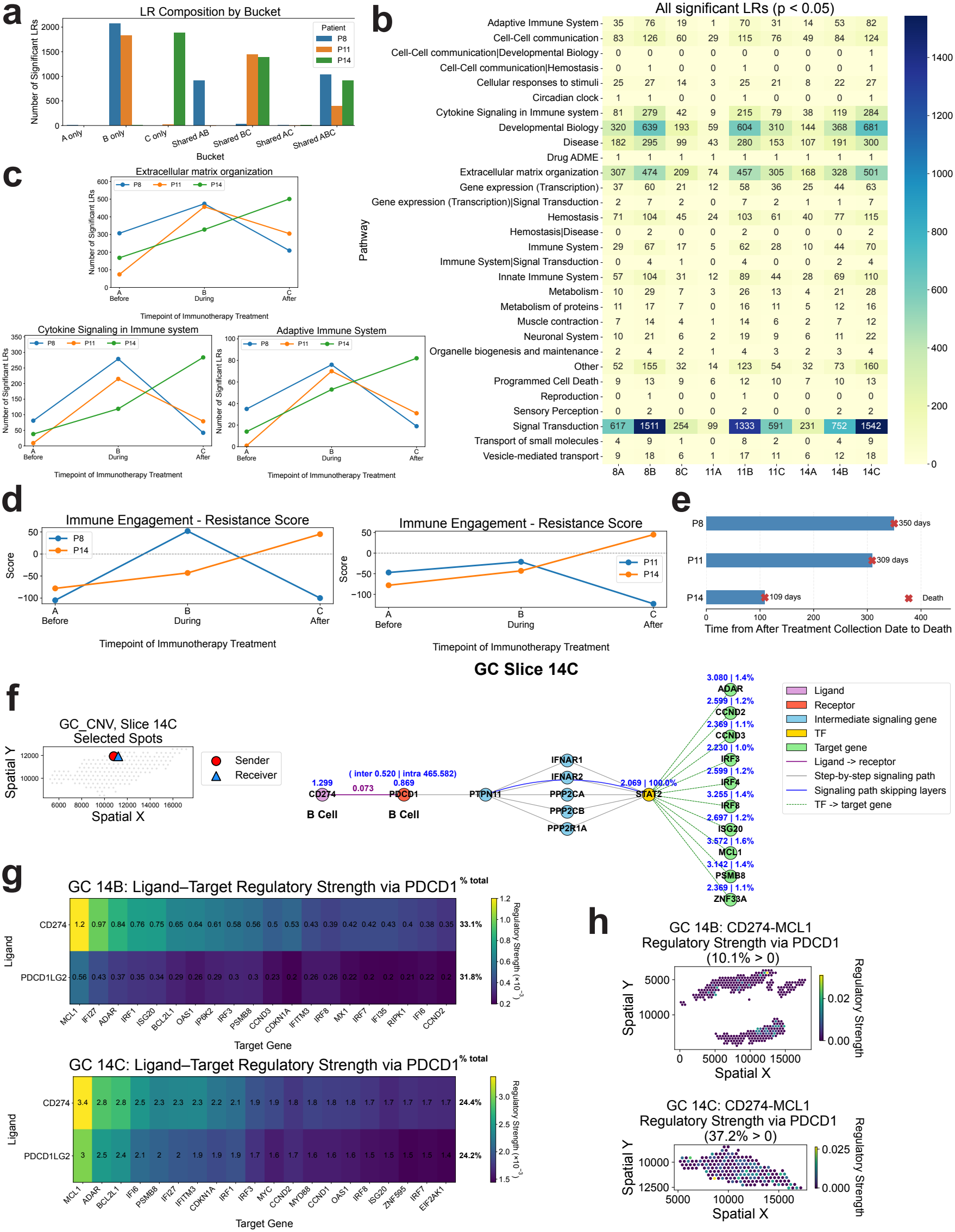
2DComFlow reveals distinct signaling dynamics associated with immunotherapy response in gastric cancer. **a**, Comparison of significant LR interactions across treatment stages between nonresponders (P8 and P11) and the responder (P14). **b**, Functional annotation of significant LR interactions using Reactome and Gene Ontology. **c**, Temporal changes in LR interactions associated with adaptive immunity, cytokine signaling, and extracellular matrix organization. **d**, Immune engagement-resistance scores across patients and treatment stages. **e**, Significant PD-1-associated communication across patients and treatment stages. **f**, Putative downstream signaling network of *CD274*-*PDCD1* between two B-cell-annotated spots in the post-treatment sample from P14. Values associated with the ligand and receptor indicate gene expression, and the connecting edge indicates intercellular communication strength. The two signaling values for *PDCD1* indicate received intercellular (left) and intracellular (right) signaling strengths. For each TF and TG, values indicate gene expression (left) and relative contribution to intracellular signaling (right). **g**, Ligand-target regulatory strengths of *CD274* and *PDCD1LG2* through *PDCD1* in P14 during and after treatment. **h**, Spatial distribution of inferred *CD274*-*MCL1* regulatory strength through *PDCD1* in P14 during and after treatment. A, B, and C denote samples collected before, during, and after nivolumab treatment, respectively.

To investigate the biological processes associated with these distinct temporal patterns, we annotated significant LR interactions with their corresponding biological pathways and processes using the Reactome Knowledgebase^65^ and Gene Ontology (GO)^66, 67^ (Fig. 6b). The complete list of annotations is provided in Supplementary Table 1. Signal Transduction, Developmental Biology, Extracellular Matrix Organization, and immune-related pathways accounted for a substantial proportion of the inferred interactions across patients. In P8 and P11, most pathways exhibited an increase during treatment followed by a decline after treatment. For example, the number of Signal Transduction interactions in P8 increased from 617 before treatment to 1,511 during treatment, before decreasing to 254 after treatment. A similar pattern was observed in P11, with 99, 1,333, and 591 interactions across the three stages, respectively. In contrast, P14 exhibited a progressive increase from231 before treatment to 752 during treatment and 1,542 after treatment. These differences indicate that the temporal organization of inferred signaling pathways varied substantially between responders and non-responders.

The contrasting trajectories were particularly evident in pathways associated with immune regulation and tumor-stroma communication (Fig. 6c). Interactions assigned to the Adaptive Immune System, Cytokine Signaling in Immune System, and Extracellular Matrix Organization pathways increased during treatment and subsequently declined in P8 and P11, whereas all three categories continued to increase after treatment in P14. In particular, cytokine signaling interactions in P14 increased from 38 before treatment to 119 during treatment and 284 after treatment. Extracellular matrix-associated interactions similarly increased from 168 to 328 and 501, respectively. Thus, whereas the non-responders exhibited predominantly transient increases in immune-associated and stromal communication, P14 showed sustained expansion of these inferred signaling programs after treatment. The concurrent increase in immune- and extracellular matrix-associated interactions suggests that immune engagement and stromal remodeling may coexist in the post-treatment tumor microenvironment.

To further characterize the balance between immune-associated and potentially resistance-related communication, we calculated a composite immune engagement-resistance score for each patient and treatment stage (Fig. 6d). This score summarizes the relative contributions of immune adhesion-associated communication and pathways associated with extracellular matrix remodeling, TGF-beta signaling, angiogenesis, and receptor tyrosine kinase-related processes. In P8, the score increased from approximately −105 before treatment to +52 during treatment, before declining to approximately −100 after treatment. P11 exhibited a smaller increase from −47 to −20 during treatment, followed by a decrease to approximately −123 after treatment. In contrast, P14 showed a progressive increase from approximately −78 before treatment to −43 during treatment and +45 after treatment. These findings indicate that P14 exhibited a sustained shift toward a higher relative immune engagement-resistance score, whereas both non-responders showed declining scores after treatment. Because this composite score is derived from predefined signaling categories, it should be interpreted as a summary of inferred communication patterns rather than a direct measure of functional immune activity or treatment resistance.

Despite the initial clinical response observed in P14, the interval between post-treatment sample collection and death was shortest for this patient (109 days), compared with 309 days for P11 and 350 days for P8. These intervals cannot be directly interpreted as differences in treatment efficacy because of potential variation in sampling time, disease progression, and other clinical factors. Nevertheless, the observations highlight that an initial clinical response does not necessarily correspond to prolonged survival. Notably, the sustained increase in immune-associated communication in P14 occurred alongside increased extracellular matrix-associated interactions, suggesting that immune-related and potentially tumor-supportive stromal programs may coexist following checkpoint blockade.

To investigate the molecular interactions potentially underlying these longitudinal differences, we focused on the PD-1 checkpoint axis targeted by nivolumab, including *CD274* (PD-L1)-*PDCD1* (PD-1) and *PDCD1LG2* (PD-L2)-*PDCD1* interactions.^56^ Neither LR pair exhibited significant cell-type-specific communication before treatment. Both interactions became significant during treatment, but remained detectable after treatment only in P14, whereas they were no longer significant in P8 or P11 (Supplementary Fig. 5). This persistence was observed across multiple cell-type pairs, indicating sustained expression-based communication potential involving the PD-1 axis in the post-treatment tumor microenvironment of P14. Importantly, these predictions reflect inferred LR-mediated communication and do not directly establish functional PD-1 signaling or receptor occupancy during nivolumab treatment.

We next investigated the intracellular regulatory programs associated with the *CD274*-*PDCD1* interaction in the post-treatment sample from P14 (slice 14C). Given the significant interaction between B-cell-associated populations, we selected a pair of spatial spots annotated as B cells and reconstructed the putative downstream signaling network linking *PDCD1* to intracellular signaling components, TFs, and TGs (Fig. 6f). The inferred network included *PTPN11* (SHP2), the type I interferon receptor components *IFNAR1* and *IFNAR2*, and protein phosphatase 2A components *PPP2CA, PPP2CB*, and *PPP2R1A*, with predicted signaling connections converging on the transcription factor *STAT2*. This network illustrates how ComFlow associates extracellular LR interactions with receiver-specific intracellular regulatory programs.

The inferred *STAT2*-associated regulatory network included TGs involved in interferon responses, cell survival, and immune regulation, such as *ADAR, MCL1, IRF3, IRF4, IRF8, ISG20, PSMB8, CCND2*, and *CCND3*. Among these genes, *MCL1* encodes an anti-apoptotic protein involved in cell survival, whereas *ADAR* regulates RNA editing and interferon-associated responses. The presence of these targets suggests that the inferred PD-1-associated communication may be linked to transcriptional programs involved in interferon signaling and cellular survival. However, these regulatory relationships are computational predictions and do not establish direct activation of the corresponding pathways by PD-1 signaling.

To determine whether these predicted regulatory programs changed across treatment stages, we compared ligand-target regulatory strengths between the during-treatment (14B) and post-treatment (14C) samples from P14 (Fig. 6g). *MCL1* was the highest-ranked target associated with both *CD274* and *PDCD1LG2* at both time points. The inferred *CD274*-*MCL1* regulatory strength increased from approximately 1.2 × 10^*−*3^ during treatment to 3.4 × 10^*−*3^ after treatment, representing an approximately 2.8-fold increase. Similarly, the inferred *PDCD1LG2*-*MCL1* regulatory strength increased from 0.56×10^*−*3^ to 3.0 × 10^*−*3^, corresponding to an approximately 5.4-fold increase. Increased regulatory strengths were also observed for several interferon-associated and survival-related genes, including *ADAR, BCL2L1, IFI6, IFI27*, and *IFITM3*. These findings indicate that the post-treatment sample from P14 exhibited stronger predicted associations between PD-1-related communication and transcriptional programs involved in interferon responses and cell survival.

We further examined the spatial distribution of inferred *CD274*-*MCL1* regulatory activity across the during- and post-treatment samples (Fig. 6h). The proportion of spatial spots exhibiting non-zero regulatory strength increased from 10.1% during treatment to 37.2% after treatment, corresponding to a 3.7-fold increase. This expansion indicates that the predicted regulatory association became more spatially widespread in the post-treatment sample, consistent with the increased aggregate ligand-target regulatory strength. Together, these analyses demonstrate that ComFlow can characterize both the magnitude and spatial distribution of LR-associated downstream regulatory activity across treatment stages.

Collectively, these results reveal distinct longitudinal patterns of inferred CCC associated with nivolumab response in gastric cancer. Whereas the two non-responders exhibited predominantly transient increases in immune-associated and stromal communication during treatment, the responder showed sustained post-treatment expansion of these signaling programs. Further analysis of P14 identified persistent PD-1-associated communication together with increased predicted regulatory activity involving interferon-related genes and the anti-apoptotic factor *MCL1*. These findings illustrate the ability of ComFlow to connect longitudinal changes in extracellular communication with receiver-specific intracellular regulatory programs. Although the small patient cohort and observational nature of the data preclude causal conclusions, the identified signaling patterns provide candidate molecular mechanisms for further investigation of tumor microenvironment remodeling and adaptive responses to immune checkpoint blockade.

### Intracellular signaling constraints reveal coordinated remodeling of ligand-receptor communication networks following spared nerve injury

To investigate how peripheral nerve injury alters CCC in the spinal cord, we applied 2DComFlow to ST data from mice subjected to SNI or Sham surgery. We focused on changes in cell-type-specific communication networks and their associated intracellular regulatory programs to determine whether integrating downstream signaling information could reveal molecular interactions potentially involved in injury-associated spinal circuit remodeling. We also compared 2DComFlow with COMMOT, which infers spatial LR communication without explicitly incorporating downstream intracellular signaling into its optimization framework.

The SC dataset comprised two consecutive tissue sections from an SNI mouse and two from a Sham-operated mouse. Each section was profiled using multiplexed error-robust fluorescence in situ hybridization (MERFISH), providing single-cell spatial resolution but measuring approximately 500 genes. To expand the molecular coverage required for LR and downstream regulatory inference, we applied Tangram^10^ to predict the expression of unmeasured genes using reference transcriptomic profiles. This procedure expanded the expression profiles from approximately 500 measured genes to 23,116 measured and imputed genes, enabling the analysis of additional LR interactions and intracellular signaling pathways. Because these additional genes were computationally inferred rather than directly measured, the resulting communication networks should be interpreted as predictions informed by both observed and imputed expression profiles. Details of the imputation procedure are provided in the Methods.

We first compared cell-type-specific LR communication networks between Sham and SNI conditions by ranking cell types according to their aggregate outgoing (sender) and incoming (receiver) communication strengths (Fig. 7b). The resulting rankings revealed a marked redistribution of communication prominence following peripheral nerve injury. Cell-type rankings between Sham and SNI were negatively correlated for both outgoing (Spearman’s *ρ* = −0.54, *P* = 9.3 × 10^*−*5^) and incoming (Spearman’s *ρ* = −0.55, *P* = 6.4 × 10^*−*5^) communication strengths. These negative correlations indicate that cell types with relatively high communication rankings under Sham conditions tended to occupy lower positions following SNI, whereas previously lower-ranked populations tended to gain relative prominence. Thus, peripheral nerve injury was associated with substantial reorganization of the inferred communication hierarchy, although changes in relative rankings do not necessarily indicate corresponding changes in absolute communication strength.

**Figure 7.**
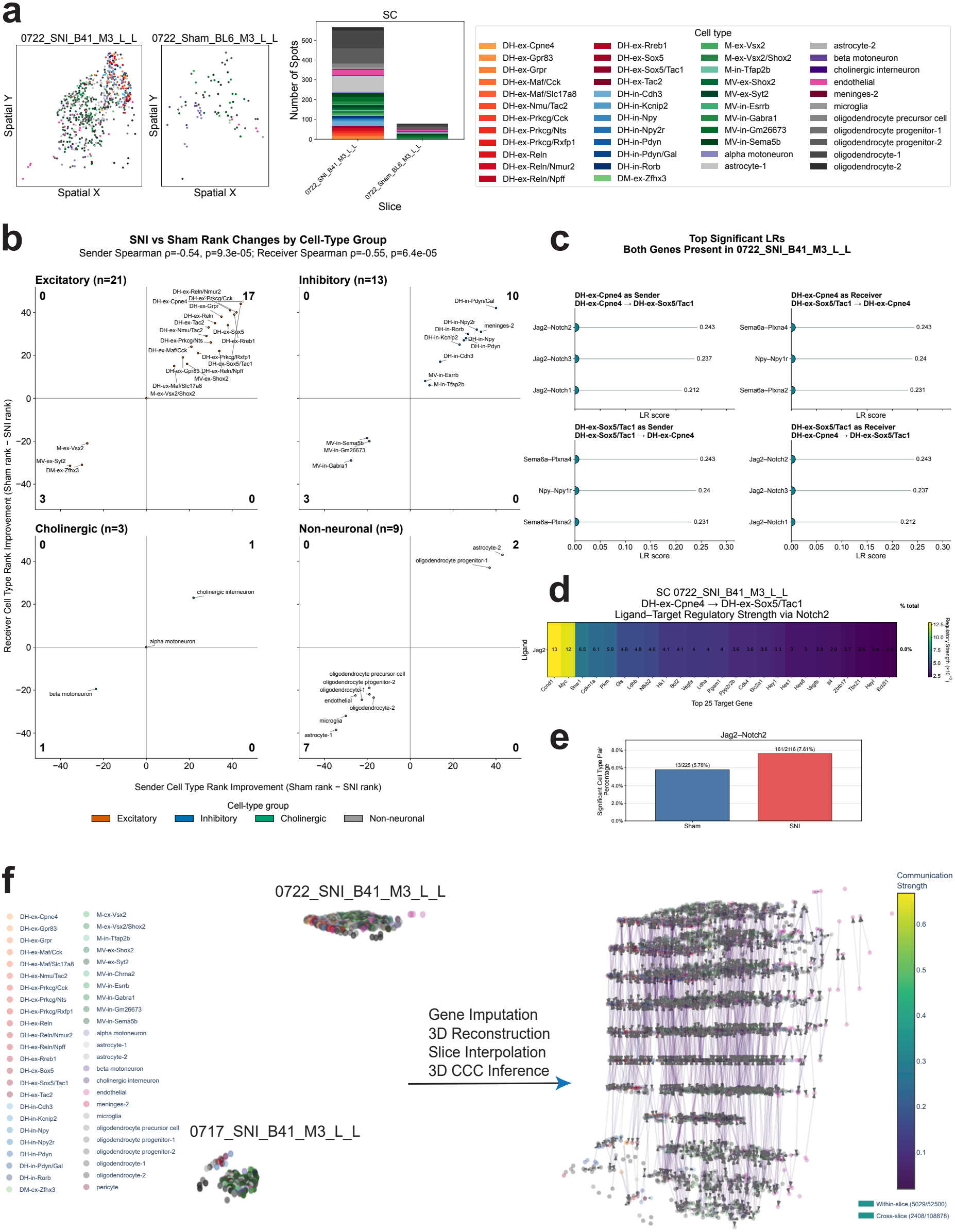
ComFlow reveals injury-associated remodeling of cellular communication and downstream regulatory programs in the mouse spinal cord. **a**, Spatial distribution (left) and composition (right) of annotated cell types in lumbar spinal cord sections from Sham and spared nerve injury (SNI) mice. **b**, Cell-type rankings by aggregate outgoing and incoming communication strength in Sham and SNI. **c**, Top three LR interactions involving genes detected in the original SNI sections before imputation, between DH-ex-Cpne4 and DH-ex-Sox5/Tac1 neurons and their top-ranked sender and receiver partners. **d**, Ligand–target regulatory strength of *Jag2* –*Notch2* signaling from DH-ex-Cpne4 to DH-ex-Sox5/Tac1 neurons. **e**, Proportion of cell-type pairs with significant *Jag2* – *Notch2* communication in Sham and SNI. **f**, Left, two adjacent SNI spinal cord sections approximately 250 µm apart (`0717_SNI_B41_M3_L_L and 0722_SNI_B41_M3_L_L`). Right, 3D *Jag2* –*Notch2* communication inferred by 3DComFlow after gene imputation, 3D reconstruction and interpolation of nine sections between the two observed sections. For within- and cross-slice interactions, values indicate the numbers of nonzero (positive) interactions shown and in total, respectively.

This reorganization was particularly evident among dorsal horn neuronal populations. Of the 21 excitatory neuronal populations examined, 17 exhibited improved rankings in both outgoing and incoming communication strength following SNI, whereas three showed declines in both dimensions (Fig. 7b). Among these populations, excitatory neurons characterized by *Cpne4* (DH-ex-Cpne4) and *Sox5* /*Tac1* (DH-ex-Sox5/Tac1) displayed increased relative communication prominence following injury. A similar pattern was observed among inhibitory neurons, with 10 of 13 populations exhibiting improved sender and receiver rankings. In contrast, non-neuronal populations predominantly shifted towards lower communication rankings, with seven of nine populations declining in both dimensions. These contrasting shifts suggest a redistribution of inferred communication prominence toward neuronal populations following SNI, particularly excitatory dorsal horn neurons, accompanied by reduced relative prominence of non-neuronal populations. The coordinated changes in outgoing and incoming rankings further indicate that neuronal populations became more prominent as both potential signaling sources and recipients within the inferred communication network.

To identify candidate molecular interactions underlying this reorganization, we examined the top three LR interactions between DH-ex-Cpne4 and DH-ex-Sox5/Tac1 neurons and their respective highest-ranked sender and receiver partners in the SNI section (Fig. 7c). Notably, DH-ex-Cpne4 and DH-ex-Sox5/Tac1 emerged as each other’s top-ranked communication partners in both sender and receiver analyses, resulting in a diagonally symmetric arrangement of the four panels (Fig. 7c). This reciprocal prioritization highlights a prominent communication relationship between these two excitatory dorsal horn neuronal populations following peripheral nerve injury.

For signaling from DH-ex-Cpne4 sender neurons to DH-ex-Sox5/Tac1 receiver neurons, the three highest-scoring interactions involved *Jag2* and members of the Notch receptor family: *Jag2*-*Notch2* (communication score = 0.243), *Jag2*-*Notch3* (0.237), and *Jag2*-*Notch1* (0.212) (Fig. 7c). Jagged2 (*Jag2*) is a canonical ligand of Notch receptors,^68^ and *Notch1, Notch2*, and *Notch3* have previously been implicated in neuropathic pain-associated processes.^69^ The consistent prioritization of *Jag2* interactions with three Notch receptors suggests that Notch-associated communication represents a prominent predicted signaling program from DH-ex-Cpne4 to DH-ex-Sox5/Tac1 neurons following SNI. This finding is biologically relevant given the established roles of Notch signaling in neuronal development, cell-state regulation, and injury-associated responses.

In the opposite direction, from DH-ex-Sox5/Tac1 to DH-ex-Cpne4 neurons, the highest-scoring interactions were *Sema6a*-*Plxna4* (0.243), *Npy*-*Npy1r* (0.240), and *Sema6a*-*Plxna2* (0.231) (Fig. 7c). These interactions implicate two distinct signaling systems: semaphorin-plexin signaling, which regulates neuronal connectivity and axon guidance, and neuropeptide Y signaling, which has been associated with modulation of spinal nociceptive transmission. Previous studies have implicated spinal *Npy*-*Npy1r* signaling in the suppression of nociceptive activity and attenuation of neuropathic pain following peripheral nerve injury.^70^ Similarly, *Sema6a*-*Plxna2* /*Plxna4* interactions are consistent with the established roles of semaphorin-plexin signaling in neuronal connectivity and structural organization.^71^ The prominence of Notch-associated interactions in one direction and semaphorin-plexin and neuropeptide-associated interactions in the opposite direction indicates molecularly asymmetric communication between these two excitatory neuronal populations. These findings suggest that reciprocal communication prominence does not necessarily imply equivalent signaling mechanisms, highlighting the importance of resolving LR interactions according to sender-receiver direction.

Given the prominent *Jag2*-*Notch2* interaction, we next investigated its associated downstream intracellular regulatory program in DH-ex-Sox5/Tac1 receiver neurons (Fig. 7d). By integrating the inferred intercellular *Jag2*-*Notch2* communication with receptor-associated intracellular signaling pathways, 2DComFlow identified candidate downstream transcriptional targets, including *Ccnd1* and *Myc*, which exhibited the strongest predicted regulatory associations among the displayed genes. Both genes are key regulators of cell-cycle progression and cellular proliferation,^72^ suggesting that the predicted *Jag2* - *Notch2* interaction may be associated with transcriptional programs involved in neuronal adaptation following injury. Importantly, these ligand-target associations represent computationally inferred regulatory relationships rather than direct evidence that *Jag2* - *Notch2* signaling activates *Ccnd1* or *Myc* in injured spinal neurons. Nevertheless, this analysis illustrates the ability of ComFlow to connect a specific intercellular LR interaction to a receiver-population-specific downstream regulatory program, providing molecular context beyond the identification of extracellular communication alone.

Furthermore, we assessed the significance of *Jag2* - *Notch2* signaling across cell-type pairs in both SNI and Sham slices collected on 07/22 (Supplementary Fig. 6). The fraction of cell-type pairs exhibiting significant *Jag2*-*Notch2* interactions was higher in SNI than in Sham (7.61% versus 5.78%; Fig. 7e), further supporting enhanced *Jag2*-*Notch2* signaling following SNI.

We next investigated whether incorporating cross-slice interactions could provide additional information beyond conventional within-slice CCC analysis. We registered the SNI slices collected on 07/17 and 07/22, together with their imputed gene-expression profiles, into a common coordinate system using our 3D model. The two slices were separated by approximately 250 µm. We then applied SpatialZ^11^ to interpolate nine intermediate slices between the two observed slices and used 3DComFlow to infer both within- and cross-slice CCC across the resulting 11-slice volume (Fig. 7f). Visualization of the top 7% of inferred *Jag2*-*Notch2* signaling interactions revealed extensive communication both within and across slices (Fig. 7f). Notably, the number of positive cross-slice *Jag2*-*Notch2* interactions (108,878) was approximately twice that of positive within-slice interactions (52,500). These results demonstrate that, when adjacent spatial sections are available, a substantial fraction of inferred signaling may occur across sections and would therefore be overlooked by analyses restricted to individual slices, highlighting the importance of three-dimensional CCC inference.

Collectively, these analyses reveal substantial injury-associated reorganization of inferred communication hierarchies in the mouse spinal cord, characterized by increased relative signaling prominence of neuronal populations and reduced relative prominence of non-neuronal populations. Within this reorganized network, DH-ex-Cpne4 and DH-ex-Sox5/Tac1 neurons emerged as prominent reciprocal communication partners, but with distinct directional signaling programs involving *Jag2*-Notch receptors, *Sema6a*-plexin receptors, and *Npy*-*Npy1r*. By linking the predicted *Jag2*-*Notch2* interaction to downstream regulatory targets, including *Ccnd1* and *Myc*, ComFlow further connected changes in intercellular communication to candidate intracellular transcriptional responses. These results demonstrate how incorporating intracellular signaling information can extend the interpretation of spatial LR communication networks and nominate Notch-associated signaling between excitatory dorsal horn neuronal subtypes as a candidate pathway for further investigation in injury-associated spinal circuit remodeling.

## Discussion

ComFlow provides a unified computational framework for integrating intercellular communication with context-specific intracellular signaling in two- and three-dimensional tissues. A central methodological advance of ComFlow is the incorporation of receiver-specific intracellular signaling profiles directly into a global optimal transport objective, rather than treating downstream regulatory responses solely as a post hoc interpretation of inferred LR interactions. By jointly accounting for spatial constraints, competition for signaling resources, and downstream transcriptional activity, ComFlow connects extracellular communication to the molecular states of recipient cells. This formulation extends spatial CCC inference beyond identifying which cells communicate and through which LR pairs, towards understanding the putative intracellular regulatory programs associated with individual communication events.

Across five human and mouse ST datasets, ComFlow consistently achieved greater concordance between inferred intercellular communication and intracellular signaling than four existing methods. These results demonstrate the ability of the optimization framework to integrate extracellular and intracellular signaling information across diverse tissue contexts. Importantly, because intracellular signaling profiles directly inform the optimization objective, this concordance reflects consistency between the two modeled signaling components rather than independent validation of communication accuracy. Nevertheless, incorporating downstream signaling information can alter the prioritization of biologically relevant interactions. In human breast cancer, for example, 2DComFlow more prominently recovered the *APOE*-*TREM2* signaling axis than COMMOT and linked this interaction to putative downstream regulatory targets, including *CD274* and *IGFBP7*. Such interaction-specific regulatory attribution provides molecular context for interpreting inferred communication networks and prioritizing candidate signaling mechanisms for experimental investigation.

An additional contribution of ComFlow is its extension of CCC inference from individual tissue sections to reconstructed three-dimensional tissues. Rather than simply increasing the number of detectable interactions, incorporating tissue-depth information can alter the molecular composition of inferred communication networks by accounting for spatial relationships that are inaccessible to independent two-dimensional analyses. In the human DLPFC, three-dimensional inference prioritized interactions associated with axon-glia organization, white matter integrity, and extracellular matrix organization, complementing the layer-associated communication patterns identified by two-dimensional inference. Similarly, in human breast cancer, three-dimensional inference highlighted extracellular matrix and desmoplastic tumor-stroma interactions that were less prominent in individual-section analyses. These findings suggest that tissue geometry is an important determinant of inferred communication landscapes and that two- and three-dimensional analyses provide complementary perspectives on spatial signaling organization. The compatibility of 3DComFlow with spatial coordinates generated by different tissue reconstruction methods further facilitates its application to emerging three-dimensional spatial omics datasets.

Beyond characterizing spatial communication networks, ComFlow provides a means to investigate how extracellular interactions and their associated intracellular regulatory programs vary across biological conditions. In longitudinal gastric cancer samples, ComFlow revealed distinct trajectories of immune-associated and stromal communication during and after nivolumab treatment. The persistence of inferred PD-1-associated communication and increased regulatory associations with interferon-related genes and *MCL1* in the responder illustrate how longitudinal CCC analysis can nominate candidate molecular programs associated with tumor microenvironment remodeling. In the mouse spinal cord, ComFlow identified a redistribution of relative communication prominence towards neuronal populations following SNI and revealed molecularly asymmetric communication between excitatory dorsal horn neuronal subtypes. Linking *Jag2*-*Notch2* communication to candidate downstream targets, including *Ccnd1* and *Myc*, further illustrates the potential of ComFlow to connect tissue-level communication changes with context-specific transcriptional programs. Together, these applications highlight the utility of integrating extracellular and intracellular signaling for generating mechanistic hypotheses across disease contexts.

ComFlow infers intercellular communication and intracellular regulatory activity from spatial gene expression and prior signaling knowledge. As with other transcriptomics-based approaches, the inferred interactions represent putative signaling relationships rather than direct measurements of molecular activity. The current formulation attributes receptor-associated downstream activity to individual incoming LR interactions according to their inferred communication strengths. Incorporating additional molecular information, such as protein abundance and pathway activation, could further refine ligand-specific regulatory inference and facilitate experimental validation.

ComFlow is particularly well suited to transcriptome-wide ST datasets with sufficient coverage of ligands, receptors, and downstream regulatory genes. For targeted ST platforms with limited gene panels, gene expression imputation using appropriate reference datasets can expand signaling pathway coverage, as demonstrated in our MERFISH-based spinal cord analysis. Similarly, spatial registration and slice interpolation facilitate communication inference across three-dimensional tissues. The quality of these computationally derived molecular profiles and spatial coordinates should be considered when interpreting the resulting communication networks.

Future extensions of ComFlow could incorporate multimodal spatial measurements, uncertainty-aware inference, and temporal signaling dynamics to further improve the characterization of cellular communication. Advances in spatial profiling technologies and scalable optimization strategies will also facilitate its application to larger and more densely sampled three-dimensional tissues. Together with validation in larger biological cohorts and targeted perturbation experiments, these developments could further expand the utility of ComFlow for investigating tissue organization, disease progression, and therapeutic response.

Together, ComFlow establishes a computational framework for connecting spatially organized intercellular communication with context-specific intracellular regulatory programs. By integrating molecular signaling knowledge, spatial tissue organization, and receiver-cell transcriptional states within a unified optimization framework, ComFlow provides a foundation for investigating how cellular interactions are associated with molecular responses in complex biological systems.

## Methods

We developed ComFlow, a framework based on sOT, to infer CCC strengths both between cell/spot pairs and within individual cells/spots from ST data. In this section, we first describe the ComFlow model in detail, including the definition of communication cost, the estimation of intracellular signaling strength mediated by each receptor, and the simultaneous modeling of inter- and intracellular communication. We then explain how the model is solved using entropic regularization of sOT and Sinkhorn iterations to estimate intercellular signaling strengths between cells/spots, how the proportion of TGs contributing to intracellular signals is calculated, and how the regulatory strength of a given ligand on its TGs is quantified. We also describe the methodologies of the existing tools included in our benchmarking analysis and the parameter settings used to run them. Finally, we introduce the benchmark datasets, quantitative evaluation metrics, and computational platforms used in this study.

### ComFlow Model

We design a supervised optimal transport (sOT) framework, a global optimization problem, to construct CCC networks by explicitly modeling both intercellular and intracellular signaling at the cell or spot level. Intercellular signals are inferred based on LR types, ligand and receptor gene expression levels, and spatial distances between cells or spots, while intracellular signals are inferred from the expression of TGs regulated by their corresponding receptors. To enforce consistency between intercellular signaling and intracellular signal propagation, we incorporate a Kullback–Leibler (KL) divergence term into the model. Following the sOT formulation of,^73^ we introduce entropic regularization and solve the resulting optimization problem using Sinkhorn iterations.

For a ST dataset consisting of *n*_*s*_ spots (or cells), *n*_*l*_ ligand species, and *n*_*r*_ receptor species, the resulting sOT is formulated as below:

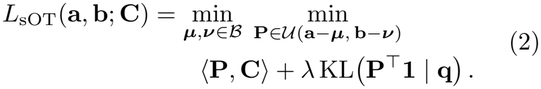

Here we have two terms in the objective function, first one for the cost of transportation, and second one measuring the inconsistency between inter- and intra-cellular interactions.

This formulation extends the sOT framework proposed in^73^ by incorporating KL divergence terms to enforce consistency between inter- and intra-cellular signaling. Our objective *L*_sOT_(**a, b**; **C**) seeks an optimal transport plan **P** that encodes inter-cellular communication signaling strengths, such that it aligns with intra-cellular signaling profiles while deviating minimally from the prescribed marginal distributions. In other words, the transport plan moves the maximal amount of mass (i.e., blocks the least mass (***µ, ν***)) while minimizing the associated transport cost and minimizing the inconsistency of communication patterns across and within cells or spots.

### The cost of transportation

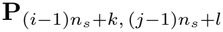 denotes the signaling strength from ligand *i* at spot *k* to receptor *j* at spot *l*, where (*i, j*) ∈ I and I is the index set of LR species pairs that can bind. 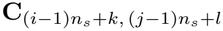 represents the signaling cost associated with 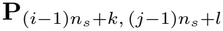.

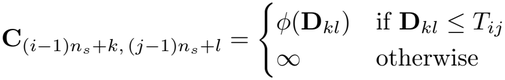

**D**_*kl*_ is the Euclidean distance between the spots *k* and *l. T*_*ij*_ is the spatial limit of signaling between LR pairs *i* − *j*, and *ϕ* is a scaling function which could be square or exponential.

Let 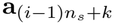 denote the expression level of ligand *i* at spot *k*, and 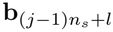 the expression level of receptor *j* at spot *l*, then we define the feasible set of transport plans as

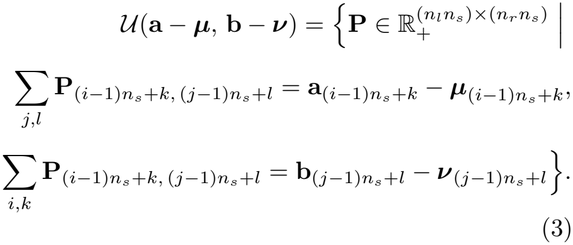

which characterizes the set of admissible transport plans **P** with untransported mass ***µ***_(*i−*1)*n*ₛ+*k*_ and 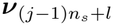. Here the feasible untransported mass ***µ*** and ***ν*** are taken from set ℬ defined below

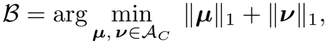

where

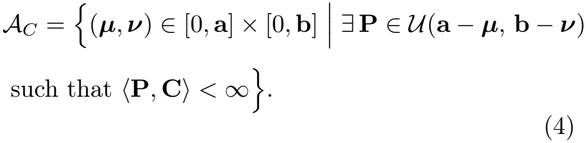

At each spot, ***µ*** records the unused supply of each ligand and ***ν*** the unfilled capacity of each receptor. Minimizing their combined mass maximizes the mass transported. Among all plans attaining this maximum, we choose one that minimizes the transport cost plus the weighted KL divergence.

#### The inconsistency between inter- and intracellular interactions

In (2), *λ* controls the weight of the generalized KL divergence

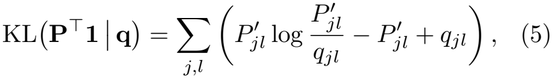

which measures the discrepancy between the incoming intercellular signal and the intracellular signaling score for each receptor at each spot. For receptor *j* at spot *l*, the total signal received from all ligands *i* and sender spots *k* is

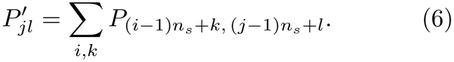

We define the corresponding intracellular score as

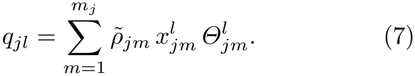

For each receptor *j*, we index its *m*_*j*_ downstreamTFs by *m* = 1, …, *m*_*j*_. Here,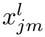 denotes the gene expression level of TF *m* in spot *l*, and 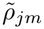 denotes the normalized pathway weight from receptor *j* to TF *m*. Let G_*jm*_ denote the set of TGs of TF *m*. For *h* ∈ *G*_*jm*_, 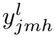 denotes the expression level of target gene *h* in spot *l*. For *h* ∉ *G*_*jm*_, we set 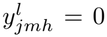. In this case, gene *h* may still be expressed in spot *l*, but its expression does not contribute to the intracellular signal through TF *m*. The total expression of these targets is

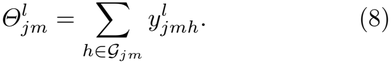

The product 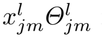 in (7) ensures that TF *m* contributes to *q*_*jl*_ only if both TF *m* and at least one of its TGs are expressed in spot *l*.

To compute 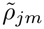, we use a random walk on the directed signaling graph of receptor *j*. Let *A*[*c, d*] count the edges from node *c* to node *d*. For each nonzero row of the adjacency matrix *A*, the one-step transition probabilities are

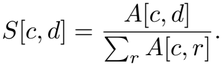

At a node with no outgoing edges, the corresponding row of *S* is zero and the walk stops. The walk starts at receptor *j* with initial row vector

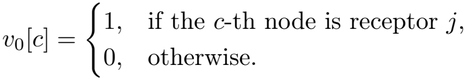

With *S* fixed, the row vector after *t* steps is

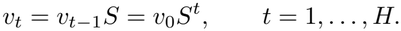

Here, *S*^*t*^ is the *t*-th matrix power of *S*, and *v*_*t*_[*c*] is the probability that the walk is at node *c* after exactly *t* steps. We set *H* = max_hop to 4 for mice and 3 for humans.^17^

Let *c*_*m*_ be the node index of TF *m* and *η*_*jm*_ the number of steps recorded from receptor *j* to TF *m*. We divide the expected number of visits to TF *m* in the first *H* steps by *η*_*jm*_ and normalize across TFs to obtain

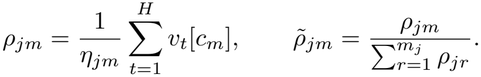

#### Equivalent formulation

We replace the maximum-mass constraint in (2) by a penalty on untransported mass.^73^ For the receptor–spot pair in column *v* = (*j* − 1)*n*_*s*_ + *l*, write *q*_*v*_ = *q*_*jl*_. When *λ >* 0, we require *q*_*v*_ = 0 ⇒ *b*_*v*_ = 0 in both formulations. This condition on the effective receiving capacity *b*_*v*_ prevents the mass constraint from forcing flow into a column where any positive inflow would incur infinite KL divergence.

Without loss of generality, we assume that all entries of **a** and **b** are strictly positive and that every row and column of the *r* × *s* cost matrix **C** contains at least one finite entry. Set *d* = min{*r, s*} and let *C*_max_ be the largest finite entry of **C**. For *λ >* 0, set *L* = max_1*≤v≤s*_ log(*b*_*v*_*/q*_*v*_). For *λ* = 0, set *L* = 0. By Lemma S1 in Supplementary Methods S4, we may take

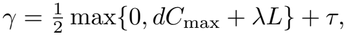

where *τ >* 0 is arbitrary and *τ* = 0 also suffices if *λ >* 0. Then (2) has the same minimizers as

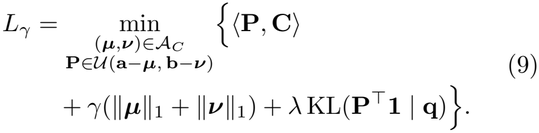

The optimal values in (2) and (9) satisfy *L*_*γ*_ = *L*_sOT_+ *γD*_*\**_, where *D*_*\**_ is the minimum total untransported mass ∥***µ***∥_1_ + ∥***ν***∥_1_. Substituting ***µ*** = **a** − **P1** and ***ν*** = **b** − **P**^⊤^**1** gives

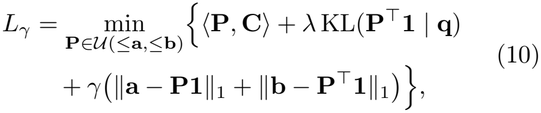

where **P** ≥ 0, **P1** ≤ **a** and **P**^⊤^**1** ≤ **b**.

#### Entropic regularization

We now consider the entropic regularization of sOT of (10) :

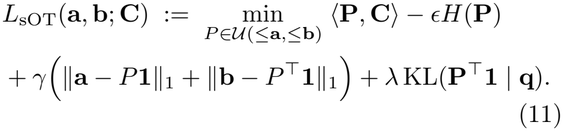

where *ϵ* is the regularization parameter.

Taking the Gibbs kernel **K** = exp(−**C***/ϵ*), (11) can be written as

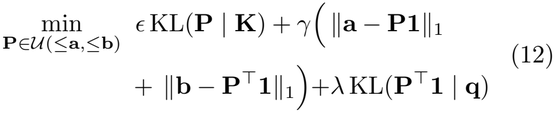

or equivalently

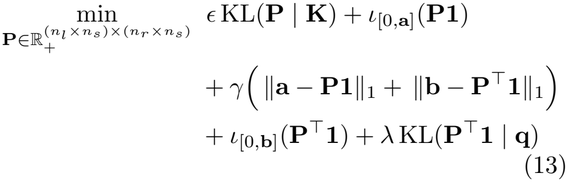

#### Sinkhorn iterations

The optimization problem in (13) can be efficiently solved using Sinkhorn iterations. In Lemma 3.1,^73^ we use the same regularization term *h*_1_:

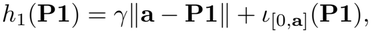

with the proximal operation with respect the KL divergence is given as

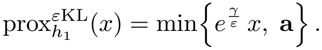

We only need to revise the regularization term *h*_2_ as follows:

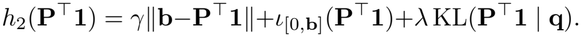

Let **y** = **P**^⊤^**1**. Then the proximal operation of *h*_2_ with respect the KL divergence is given as

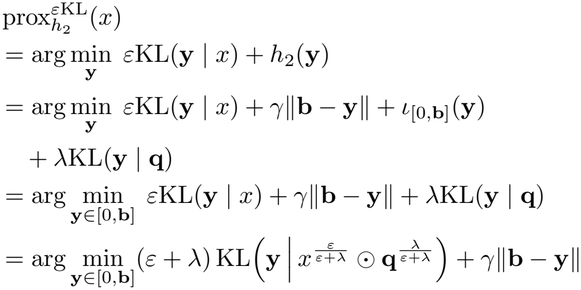

where ⊙ corresponds to entrywise multiplication of vectors.

By Lemma 3.1,^73^

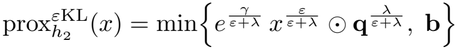

Inserting the above result to the Dykstra algorithm^74^ for KL divergence, which can be written in an implementable form,^75^ we obtain the generalized Sinkhorn iteration for entropy regularized sOT: Given **u**^0^ = **v**^0^ = 1, for any *k* = 0, 1, 2, …, execute the following steps:

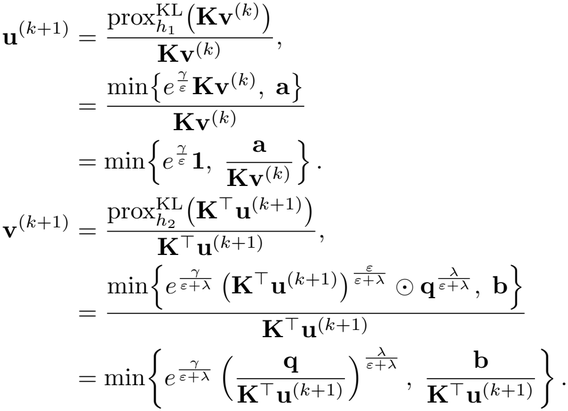

In the log-domain, noting the primal-dual relation

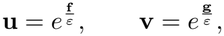

we have

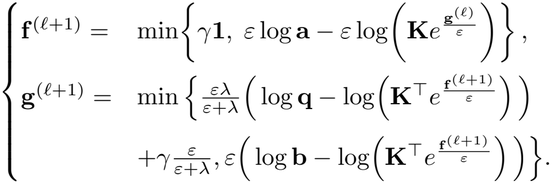

For iteration *l* ≥ 0, with arbitrary initialization **f** ^0^ and **g**^0^.

Incorporating the log-sum-exp stabilization trick, it can be further changed as:

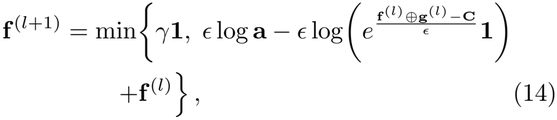

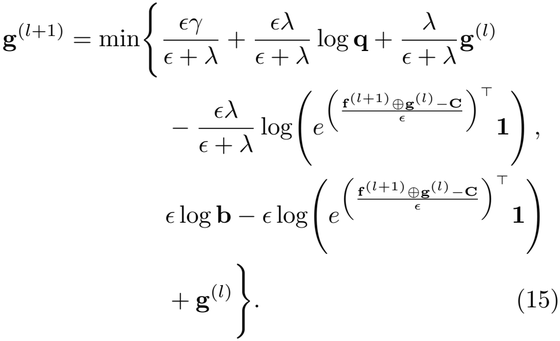

where we denoted (*f* ⊕ *g*)(*x, y*) = *f* (*x*) + *g*(*y*). The optimal transport plan is recovered as

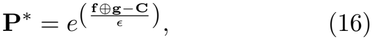

which is used to generate the results reported in the CCC section of this study.

#### Proportion of TGs in intra signal

The contribution of target gene *h* to the intra signal of receptor *l* in spot *j* is calculated as

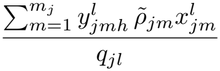

where *q*_*jl*_ denotes the intra signal of receptor *l* in spot *j*, as defined in Equation (7). The proportion of TGs in the intra-signal is indicated by the value on the right above each TG in the Downstream Flowchart shown in Fig. 3g.

#### Regulatory strength

For any sender–receiver cell pair, where sender cell *k* expresses ligand *i* and receiver cell *l* expresses receptor *j*, we assume that the regulatory strength of ligand *i* on TG *h* is the intra signal induced by ligand *i* that is transmitted to TG *h*. In addition, we assume that

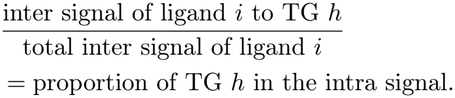

Therefore, the regulatory strength of ligand *i* in sender cell *k* on TG *h* through receptor *j* in receiver cell *l* can be calculated as

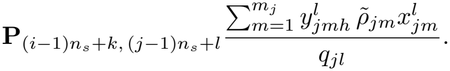

### Benchmark Tools’ Parameter Setting

COMMOT employs an OT-based model to infer intercellular communication strength but does not explicitly infer intracellular signaling pathways or quantify intracellular signaling strength. Based on the inferred intercellular signaling, COMMOT uses the tradeSeq package^76^ to identify genes that are differentially expressed with respect to the received signal strength as potential downstream target genes. These genes are further prioritized using a random forest regression model^77, 78^ that evaluates the relative contribution of received signal strength to target gene expression while accounting for the expression of other highly correlated genes. We ran COMMOT model withdis_thr = 75 for the SC dataset and 500 for all other datasets, and min_cell_pct = 0.05 for all datasets.

NICHES uses either a radius- or k-nearest-neighbor-based approach to define spatially proximal cells, such that CCC is considered only between cells located within the specified radius or among the k nearest neighbors. Communication strength between cell pairs is quantified using LR co-expression scores, calculated as the product of ligand expression in the sender cell and receptor expression in the receiver cell. NICHES does not model downstream intracellular signal transduction. We ran the RunNICHES function with only the CellToCellSpatial mode enabled, using rad.set = 75 for the SC dataset and rad.set = 500 for all other datasets. For all datasets, we set min.cells.per.gene = ceiling(ncol(per_section) * 0.05).

CellNEST infers intercellular communication using a graph attention network and reconstructs intracellular receptor-to-TF signaling pathways using breadth-first search on prior molecular interaction networks. The intracellular pathway analysis incorporates the expression of signaling genes and/or transcription factors but does not explicitly consider downstream TF target gene expression. Intercellular communication inference and intracellular pathway reconstruction are performed as separate computational procedures, with intracellular pathway information additionally used to assess the biological plausibility of inferred relay networks. CellNEST was run with `neighborhood_threshold` set to 75 for the SC dataset and 500 for all other datasets. For all datasets, `filter_min_cell` was set to 5% of the total number of cells or spots, rounded up to the nearest integer.

Spacia infers CCC using a Bayesian multiple-instance learning (MIL) framework that integrates spatial distance and gene expression to model how multiple sender cells collectively influence gene expression in a receiver cell. Spacia does not restrict sending and receiving genes to predefined ligand–receptor pairs. Sending genes can include ligands, their upstream regulators, and other genes associated with sender cell states, while receiving genes can include receptors, intracellular signaling molecules, transcription factors, and downstream target genes. Thus, Spacia can capture potential downstream transcriptional responses associated with sending gene expression without explicitly reconstructing the intracellular signaling pathways that mediate these responses. Spacia was run with dist_cutoff = 75 for the SC dataset and 500 for all other datasets.

### Three-dimensional Tissue Reconstruction

For datasets comprising multiple tissue sections, we used an in-house 3D reconstruction method to register the sections into a common spatial coordinate system. The method comprises three steps: joint clustering, local mapping, and spatial alignment. Joint clustering integrates spatial and gene expression information to identify corresponding cell or spot clusters across tissue sections. Local mapping establishes one-to-one correspondences between cells or spots within matched clusters across sections. Finally, spatial alignment refines the spatial coordinates to reconstruct a coherent 3D tissue structure. Details of the reconstruction procedure and its benchmarking results are provided in the Supplementary Methods, Supplementary Results, and Supplementary Fig. 7. Importantly, 3DComFlow is not restricted to this reconstruction method and can accommodate 3D spatial coordinates generated by other state-of-the-art tissue reconstruction methods.

### Benchmark Datasets

We employed four ST datasets comprising 19 slices and a total of 31,536 spots/cells for benchmarking. Specifically, (1) the human dorsolateral prefrontal cortex (DLPFC) Sample 3 dataset, generated using the 10x Visium platform, consists of four consecutive human DLPFC tissue sections with manual annotations of cortical layers 1-6 and white matter (WM), all obtained from a single donor.^23^ The four slices (151673, 151674, 151675, and 151676) are arranged consecutively. The first pair (151673-151674) and the last pair (151675-151676) are directly adjacent, with an inter-slice distance of 10 *µ*m, whereas the middle pair (151674-151675) is separated by 300 *µ*m. Each slice contains 3,431-3,635 spots, and the dataset includes a total of 33,538 expressed genes across all four slices.

(2)The breast cancer (BRCA_5) dataset, generated using the 10x Visium platform,^24^ consists of four consecutive tissue sections. Each section contains between 3,269 and 3,572 spatial spots, and expression profiles were measured for a total of 4,000 genes across all four sections. The cell type annotation was done by So3D.^79^

(3)The gastric cancer (GC) dataset, generated using the 10x Visium platform, consists of tissue sections from three patients (Patients 8, 11, and 14) collected at three treatment stages: before immunotherapy (Stage A), during immunotherapy (Stage B), and after immunotherapy (Stage C). Patients 8 and 11 are nonresponders to treatment, whereas Patient 14 is a responder. Each tissue section contains between 180 and 571 spatial spots and includes expression measurements for 18,085 genes. We annotated cell types in the GC dataset using Robust Cell Type Decomposition (RCTD)^80^ with reference data.^81^ Tumor cells were then distinguished from normal epithelial cells using CopyKAT.^82^

(4)The spinal cord pain (SC) dataset^25^ comprises two lumbar spinal cord tissue sections from a spared nerve injury (SNI) mouse and two sections from a Sham-operated control mouse. The SNI mouse serves as a model of neuropathic pain, whereas the sham-operated mouse provides the control condition. Both mice were 8–10 weeks old and were anesthetized with isoflurane prior to tissue collection. Lumbar spinal cord tissues were harvested and profiled using MERFISH to characterize transcriptional changes associated with neuropathic pain. The SNI and sham tissue sections contain 566 and 77 spatial spots, respectively, and each was profiled for the expression of 500 genes. Cell types in the SC dataset were annotated using an ensemble label transfer strategy that integrates four state-of-the-art methods (SingleR,^83^ Tangram,^10^ Seurat,^84^ and RCTD^80^) through a weighted majority voting framework.^25^

### Quantitative Metrics

#### Inter- vs. intracellular signaling consistency

To evaluate the consistency between inferred intercellular communication and intracellular signaling, we first computed the Spearman correlation coefficient between the inferred intercellular communication strength of each receptor and the corresponding intracellular signaling activity inferred by 2DComFlow across all cells (or spatial spots) within a tissue section. This procedure was performed separately for each receptor. The resulting correlation coefficients were then summarized using a boxplot to illustrate the overall agreement between intercellular communication and intracellular signaling across receptors.

#### Jaccard similarity

The Jaccard similarity between any two slices is computed using the sets of their top 30 LRs:

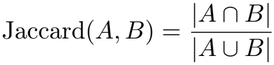

where *A* and *B* denote the sets of the top 30 LRs for the two slices.

#### Immune engagement–resistance score

We define the Immune Engagement–Resistance Score as:

Immune Engagement–Resistance Score

= Immune System

+ Adaptive Immune System

+ Cytokine Signaling in Immune system

+ Innate Immune System

− Extracellular matrix organization,

where each pathway component represents the number of statistically significant LR interactions associated with the corresponding pathway. Although Adaptive Immune System, Cytokine Signaling in Immune system, and Innate Immune System are subcategories of Immune System, the Immune System component here refers exclusively to LR interactions annotated at the parent level without assignment to a more specific immune subcategory.

We proposed this signature to distinguish immunotherapy responders from non-responders in gastric cancer, motivated by previous studies reporting that genes upregulated in responders were enriched in immune activation pathways, whereas those upregulated in non-responders were associated with extracellular matrix remodeling and immunosuppressive stromal communication.^85–88^

A higher score reflects a greater representation of immune-associated LR interactions relative to extracellular matrix-associated interactions, which we hypothesized to be associated with a favorable response to immunotherapy. The score was calculated before, during, and after treatment to characterize longitudinal changes in immune–stromal communication and their associations with treatment response.

### Gene Expression Imputation

For ST datasets with limited gene panel coverage, gene expression imputation can optionally be performed using suitable reference transcriptomic profiles to expand the molecular coverage for intercellular and intracellular signaling inference. For example, the MERFISH-based SC dataset measured approximately 500 genes, limiting the coverage of LR pairs and their downstream signaling components. We therefore applied Tangram^10^ with scRNA mouse spinal cord reference data^89^ to impute the expression of unmeasured genes, expanding the gene expression profiles to a total of 23,116 measured and imputed genes. This preprocessing step is optional and depends on the gene coverage of the ST dataset and the availability of an appropriate reference dataset.

### Slice Interpolation

The two adjacent slices from the SNI dataset, `0717_SNI_B41_M3_L_L` and `0722_SNI_B41_M3_L_L`, were separated by approximately 250 µm. We applied SpatialZ^11^ to interpolate nine intermediate slices between the two observed slices, resulting in an inter-slice spacing of approximately 25 µm.

### Computation Platform

All experiments were conducted on a computer server equipped with Intel Xeon W-2195 CPUs, running at 2.3 GHz, featuring 25MB of L3 cache and 36 CPU cores. The server was configured with 256GB of DDR4 memory operating at 2,666MHz.

For GPU configurations, the same server was used, equipped with four Quadro RTX A6000 cards, each providing 48GB of memory and 4608 CUDA cores.

## Code Availability

All code, tutorials, evaluation scripts, and related data files are freely available on GitHub^90^ https://github.com/maiziezhoulab/ComFlow under the MIT license.

## Data Availability

Dataset 1^23^ consists of four tissue sections from sample 3 of the human DLPFC dataset, available at http://research.libd.org/spatialLIBD/ with manual annotation.^91^ Dataset 2^24^ includes four slices from the human breast cancer dataset, 3Ddataset_5, available at https://so3d.bio-database.com/download.jsp with annotation.^79^ Dataset 3^25^ contains four mouse spinal cord slices and is available upon publication. Dataset 4 includes nine slices of human gastric cancer sections obtained from three donors and is available upon request.

## Author contributions

X.M.Z., Y.Zhao and Z.C. conceived and led this work. X.M.Z., M.B.X., Y.Zhao and Z.C. designed the framework. M.B.X. implemented the framework and performed the analyses. Y.Zhu, Y.H., M.K., Y.H.L. and J.H. contributed to the downstream analyses. B.L., M.R., S.M. and T.H.H. contributed to data analysis and biological interpretation. M.B.X., X.M.Z., Y.Zhao and Z.C. wrote the manuscript. All authors reviewed and approved the manuscript.

## References

1. Armingol, E., Officer, A., Harismendy, O., Lewis, N.E.: Deciphering cell–cell interactions and communication from gene expression. Nature Reviews Genetics 22(2), 71–88 (2021)

2. Su, J., Song, Y., Zhu, Z., Huang, X., Fan, J., Qiao, J., Mao, F.: Cell–cell communication: new insights and clinical implications. Signal Transduction and Targeted Therapy 9(1), 196 (2024)

3. Zhu, Y., Hu, Y., Xie, M.B., Qin, H., Szul, Z.J., Young, D.M., Yuan, W., Wang, Q., Liu, Y.H., Shen, W., et al.: Benchmarking cell type annotation in spatial transcriptomics: resolving cellular hierarchies, biological fidelity, and dynamic cell states. bioRxiv, 2026–06 (2026)

4. Wu, Y., Wang, J., Zhou, X.M., Zhao, Y., Cang, Z.: Raft-up: Robust alignment for spatial transcriptomics with explicit control of spatial distortion. arXiv preprint 2603.18249 (2026)

5. Qin, H., Hu, Y., Zhu, Y., Baek, J., Yuan, W., Meltzer, S., Zhou, X.M.: Biolace: unifying spatial geometry and marker priors for cohesive cell-type clustering in spatial transcriptomics. bioRxiv, 2025–12 (2025)

6. Hu, Y., Lin, Z., Xie, M., Yuan, W., Li, Y., Rao, M., Liu, Y.H., Shen, W., Zhang, L., Zhou, X.M.: Maskgraphene: an advanced framework for interpretable joint representation for multi-slice, multi-condition spatial transcriptomics. Genome Biology 26(1), 380 (2025)

7. Xu, K., Xu, Y., Wang, Z., Zhou, X.M., Zhang, L.: stdyer enables spatial domain clustering with dynamic graph embedding. Genome Biology 26(1), 34 (2025)

8. Hu, Y., Xie, M., Li, Y., Rao, M., Shen, W., Luo, C., Qin, H., Baek, J., Zhou, X.M.: Benchmarking clustering, alignment, and integration methods for spatial transcriptomics. Genome Biology 25(1), 212 (2024)

9. Hu, Y., Zhao, Y., Schunk, C.T., Ma, Y., Derr, T., Zhou, X.M.: Adept: Autoencoder with differentially expressed genes and imputation for robust spatial transcriptomics clustering. Iscience 26(6) (2023)

10. Biancalani, T., Scalia, G., Buffoni, L., Avasthi, R., Lu, Z., Sanger, A., Tokcan, N., Vanderburg, C.R., Segerstolpe, Å., Zhang, M., et al.: Deep learning and alignment of spatially resolved single-cell transcriptomes with tangram. Nature Methods 18(11), 1352–1362 (2021)

11. Lin, S., Wang, Z., Cui, Y., Zou, Q., Han, C., Yan, R., Yang, Z., Zhang, W., Gao, R., Song, J., et al.: Bridging the dimensional gap from planar spatial transcriptomics to 3d cell atlases. Nature Methods 23(2), 360–372 (2026)

12. Jin, S., Plikus, M.V., Nie, Q.: Cellchat for systematic analysis of cell–cell communication from single-cell transcriptomics. Nature Protocols 20(1), 180–219 (2025)

13. Raredon, M.S.B., Yang, J., Kothapalli, N., Lewis, W., Kaminski, N., Niklason, L.E., Kluger, Y.: Comprehensive visualization of cell–cell interactions in single-cell and spatial transcriptomics with niches. Bioinformatics 39(1), 775 (2023)

14. Cang, Z., Zhao, Y., Almet, A.A., Stabell, A., Ramos, R., Plikus, M.V., Atwood, S.X., Nie, Q.: Screening cell–cell communication in spatial transcriptomics via collective optimal transport. Nature Methods 20(2), 218–228 (2023)

15. Zohora, F.T., Paliwal, D., Flores-Figueroa, E., Li, J., Gao, T., Notta, F., Schwartz, G.W.: Cellnest reveals cell–cell relay networks using attention mechanisms on spatial transcriptomics. Nature Methods 22(7), 1505–1519 (2025)

16. Zhu, J., Wang, Y., Chang, W.Y., Malewska, A., Napolitano, F., Gahan, J.C., Unni, N., Zhao, M., Yuan, R., Wu, F., et al.: Mapping cellular interactions from spatially resolved transcriptomics data. Nature Methods 21(10), 1830–1842 (2024)

17. Shao, X., Li, C., Yang, H., Lu, X., Liao, J., Qian, J., Wang, K., Cheng, J., Yang, P., Chen, H., et al.: Knowledge-graph-based cell-cell communication inference for spatially resolved transcriptomic data with spatalk. Nature Communications 13(1), 4429 (2022)

18. Ramilowski, J.A., Goldberg, T., Harshbarger, J., Kloppmann, E., Lizio, M., Satagopam, V.P., Itoh, M., Kawaji, H., Carninci, P., Rost, B., et al.: A draft network of ligand–receptor-mediated multicellular signalling in human. Nature Communications 6(1), 7866 (2015)

19. Feinerman, O., Jentsch, G., Tkach, K.E., Coward, J.W., Hathorn, M.M., Sneddon, M.W., Emonet, T., Smith, K.A., Altan-Bonnet, G.: Single-cell quantification of il-2 response by effector and regulatory t cells reveals critical plasticity in immune response. Molecular Systems Biology 6, 437 (2010)

20. Yang, W., Wang, P., Xu, S., Wang, T., Luo, M., Cai, Y., Xu, C., Xue, G., Que, J., Ding, Q., et al.: Deciphering cell–cell communication at single-cell resolution for spatial transcriptomics with subgraph-based graph attention network. Nature Communications 15(1), 7101 (2024)

21. Tanevski, J., Flores, R.O.R., Gabor, A., Schapiro, D., Saez-Rodriguez, J.: Explainable multiview framework for dissecting spatial relationships from highly multiplexed data. Genome Biology 23(1), 97 (2022)

22. Garcia-Alonso, L., Lorenzi, V., Mazzeo, C.I., Alves-Lopes, J.P., Roberts, K., Sancho-Serra, C., Engelbert, J., Marečková, M., Gruhn, W.H., Botting, R.A., et al.: Single-cell roadmap of human gonadal development. Nature 607(7919), 540–547 (2022)

23. Maynard, K.R., Collado-Torres, L., Weber, L.M., Uytingco, C., Barry, B.K., Williams, S.R., Catallini, J.L., Tran, M.N., Besich, Z., Tippani, M., et al.: Transcriptome-scale spatial gene expression in the human dorsolateral prefrontal cortex. Nature Neuroscience 24(3), 425–436 (2021)

24. Mo, C.-K., Liu, J., Chen, S., Storrs, E., Targino da Costa, A.L.N., Houston, A., Wendl, M.C., Jayasinghe, R.G., Iglesia, M.D., Ma, C., et al.: Tumour evolution and microenvironment interactions in 2d and 3d space. Nature 634(8036), 1178–1186 (2024)

25. Wang, Q., Hu, Y., Zhu, Y., Chelliah, G., Peng, J., Osei-Asante, E., Sobanko, M., Sanchez, B., Ginty, D.D., Zhou, X.M., Meltzer, S.: Spatial transcriptomics reveals organizational properties of the mouse spinal cord and alterations in neuropathic pain. Proceedings of the National Academy of Sciences 123(46), 2623177123 (2026). doi:10.1073/pnas.2623177123. https://www.pnas.org/doi/pdf/10.1073/pnas.2623177123

26. De Rossi, P., Harde, E., Dupuis, J.P., Martin, L., Chounlamountri, N., Bardin, M., Watrin, C., Benetollo, C., Pernet-Gallay, K., Luhmann, H., et al.: A critical role for vegf and vegfr2 in nmda receptor synaptic function and fear-related behavior. Molecular Psychiatry 21(12), 1768–1780 (2016)

27. Lamprianou, S., Chatzopoulou, E., Thomas, J.-L., Bouyain, S., Harroch, S.: A complex between contactin-1 and the protein tyrosine phosphatase ptprz controls the development of oligodendrocyte precursor cells. Proceedings of the National Academy of Sciences 108(42), 17498–17503 (2011)

28. Herr, U.-M., Strecker, P., Storck, S.E., Thomas, C., Rabiej, V., Junker, A., Schilling, S., Schmidt, N., Dowds, C.M., Eggert, S., et al.: Lrp1 modulates app intraneuronal transport and processing in its monomeric and dimeric state. Frontiers in Molecular Neuroscience 10, 118 (2017)

29. Ornitz, D.M., Xu, J., Colvin, J.S., McEwen, D.G., MacArthur, C.A., Coulier, F., Gao, G., Goldfarb, M.: Receptor specificity of the fibroblast growth factor family. Journal of Biological Chemistry 271(25), 15292–15297 (1996)

30. Milev, P., Friedlander, D.R., Sakurai, T., Karthikeyan, L., Flad, M., Margolis, R.K., Grumet, M., Margolis, R.U.: Interactions of the chondroitin sulfate proteoglycan phosphacan, the extracellular domain of a receptor-type protein tyrosine phosphatase, with neurons, glia, and neural cell adhesion molecules. The Journal of Cell Biology 127(6), 1703–1715 (1994)

31. Mitsogiannis, M.D., Little, G.E., Mitchell, K.J.: Semaphorin-plexin signaling influences early ventral telencephalic development and thalamocortical axon guidance. Neural Development 12(1), 6 (2017)

32. Gollan, L., Salomon, D., Salzer, J.L., Peles, E.: Caspr regulates the processing of contactin and inhibits its binding to neurofascin. The Journal of Cell Biology 163(6), 1213–1218 (2003)

33. Boyle, M.E., Berglund, E.O., Murai, K.K., Weber, L., Peles, E., Ranscht, B.: Contactin orchestrates assembly of the septate-like junctions at the paranode in myelinated peripheral nerve. Neuron 30(2), 385–397 (2001)

34. Traka, M., Goutebroze, L., Denisenko, N., Bessa, M., Nifli, A., Havaki, S., Iwakura, Y., Fukamauchi, F., Watanabe, K., Soliven, B., et al.: Association of tag-1 with caspr2 is essential for the molecular organization of juxtaparanodal regions of myelinated fibers. The Journal of Cell Biology 162(6), 1161–1172 (2003)

35. Pfaff, M., Aumailley, M., Specks, U., Knolle, J., Zerwes, H.G., Timpl, R.: Integrin and arg-gly-asp dependence of cell adhesion to the native and unfolded triple helix of collagen type vi. Experimental Cell Research 206(1), 167–176 (1993)

36. Ruggiero, F., Comte, J., Cabañas, C., Garrone, R.: Structural requirements for α1β1 and α2β1 integrin mediated cell adhesion to collagen v. Journal of Cell Science 109(7), 1865–1874 (1996)

37. Hynes, R.O.: Integrins: bidirectional, allosteric signaling machines. Cell 110(6), 673–687 (2002)

38. Hayashi, A., Kasahara, T., Kametani, M., Toyota, T., Yoshikawa, T., Kato, T.: Aberrant endoplasmic reticulum stress response in lymphoblastoid cells from patients with bipolar disorder. The International Journal of Neuropsychopharmacology 12(1), 33–43 (2009)

39. Sims-Robinson, C., Zhao, S., Hur, J., Feldman, E.: Central nervous system endoplasmic reticulum stress in a murine model of type 2 diabetes. Diabetologia 55(8), 2276–2284 (2012)

40. Regulation, H.: The unfolded protein response: from stress pathway to. Science 1209038(1081), 334 (2011)

41. Hetz, C., Zhang, K., Kaufman, R.J.: Mechanisms, regulation and functions of the unfolded protein response. Nature Reviews Molecular Cell Biology 21(8), 421–438 (2020)

42. Katoh, M., Katoh, M.: Precision medicine for human cancers with notch signaling dysregulation. International Journal of Molecular Medicine 45(2), 279–297 (2020)

43. Lazzaretti, D., Tournier, I., Izaurralde, E.: The c-terminal domains of human tnrc6a, tnrc6b, and tnrc6c silence bound transcripts independently of argonaute proteins. RNA 15(6), 1059–1066 (2009)

44. Villaescusa, J.C., Li, B., Toledo, E.M., Rivetti di Val Cervo, P., Yang, S., Stott, S.R., Kaiser, K., Islam, S., Gyllborg, D., Laguna-Goya, R., et al.: A pbx1 transcriptional network controls dopaminergic neuron development and is impaired in parkinson’s disease. The EMBO Journal 35(18), 3 (2016)

45. Spencer, K.S., Graus-Porta, D., Leng, J., Hynes, N.E., Klemke, R.L.: Erbb2 is necessary for induction of carcinoma cell invasion by erbb family receptor tyrosine kinases. The Journal of Cell Biology 148(2), 385–397 (2000)

46. Mehta, V., Pang, K.-L., Rozbesky, D., Nather, K., Keen, A., Lachowski, D., Kong, Y., Karia, D., Ameismeier, M., Huang, J., et al.: The guidance receptor plexin d1 is a mechanosensor in endothelial cells. Nature 578(7794), 290–295 (2020)

47. Höffken, V., Hermann, A., Pavenstädt, H., Kremerskothen, J.: Wwc proteins: important regulators of hippo signaling in cancer. Cancers 13(2), 306 (2021)

48. Khantakova, D., Brioschi, S., Molgora, M.: Exploring the impact of trem2 in tumor-associated macrophages. Vaccines 10(6), 943 (2022)

49. Chen, Y.-C., Chen, C.-C., Chen, R.-F., Chen, H.-H., Chen, P.-M.: Spp1 mrna expression is associated with m2 macrophage infiltration and poor prognosis in triple-negative breast cancer. Current Issues in Molecular Biology 46(12), 13499–13513 (2024)

50. Choi, Y., Shim, M., Kim, S.H., Kim, D.K., Jeong, J., Byeon, J., Jang, G., Kim, J.-Y., Robson, P., Lee, C., et al.: Single-cell transcriptomics of the myeloid milieu reveals an angiogenic niche in triple-negative breast cancer. Experimental & Molecular Medicine 57(11), 2487–2504 (2025)

51. Huang, R., Zhan, Z., Huang, S., Cao, W., Li, J., Mao, M.: Tumor-promoting crosstalk of mmp11 fibroblasts and spp1 macrophages drive poor prognosis in breast cancer: Integrated multi-omics analysis. ImmunoTargets and Therapy, 564498 (2026)

52. Bugler-Lamb, A., Guilliams, M.: Myeloid cells trem down anti-tumor responses. Cell 182(4), 796–798 (2020)

53. Timperi, E., Gueguen, P., Molgora, M., Magagna, I., Kieffer, Y., Lopez-Lastra, S., Sirven, P., Baudrin, L.G., Baulande, S., Nicolas, A., et al.: Lipid-associated macrophages are induced by cancer-associated fibroblasts and mediate immune suppression in breast cancer. Cancer Research 82(18), 3291–3306 (2022)

54. Elfstrum, A.K., Bapat, A.S., Schwertfeger, K.L.: Defining and targeting macrophage heterogeneity in the mammary gland and breast cancer. Cancer Medicine 13(3), 7053 (2024)

55. Huang, Y., Fang, W.: Trem2-mediated regulation of myeloid cells in the tumor microenvironment: new insights and therapeutic prospects. npj Precision Oncology 9(1), 359 (2025)

56. Wang, C., Thudium, K.B., Han, M., Wang, X.-T., Huang, H., Feingersh, D., Garcia, C., Wu, Y., Kuhne, M., Srinivasan, M., et al.: In vitro characterization of the anti-pd-1 antibody nivolumab, bms-936558, and in vivo toxicology in non-human primates. Cancer Immunology Research 2(9), 846–856 (2014)

57. Lit, K.K., Zhirenova, Z., Blocki, A.: Insulin-like growth factor-binding protein 7 (igfbp7): A microenvironment-dependent regulator of angiogenesis and vascular remodeling. Frontiers in Cell and Developmental Biology 12, 1421438 (2024)

58. Giussani, M., Landoni, E., Merlino, G., Turdo, F., Veneroni, S., Paolini, B., Cappelletti, V., Miceli, R., Orlandi, R., Triulzi, T., et al.: Extracellular matrix proteins as diagnostic markers of breast carcinoma. Journal of Cellular Physiology 233(8), 6280–6290 (2018)

59. Englund, E., Bartoschek, M., Reitsma, B., Jacobsson, L., Escudero-Esparza, A., Orimo, A., Leandersson, K., Hagerling, C., Aspberg, A., Storm, P., et al.: Cartilage oligomeric matrix protein contributes to the development and metastasis of breast cancer. Oncogene 35(43), 5585–5596 (2016)

60. Nara, Y., Kato, Y., Torii, Y., Tsuji, Y., Nakagaki, S., Goto, S., Isobe, H., Nakashima, N., Takeuchi, J.: Immunohistochemical localization of extracellular matrix components in human breast tumours with special reference to pg-m/versican. The Histochemical Journal 29(1), 21–30 (1997)

61. Ricciardelli, C., Brooks, J.H., Suwiwat, S., Sakko, A.J., Mayne, K., Raymond, W.A., Seshadri, R., LeBaron, R.G., Horsfall, D.J.: Regulation of stromal versican expression by breast cancer cells and importance to relapse-free survival in patients with nodenegative primary breast cancer. Clinical Cancer Research 8(4), 1054–1060 (2002)

62. Suwiwat, S., Ricciardelli, C., Tammi, R., Tammi, M., Auvinen, P., Kosma, V.-M., LeBaron, R.G., Raymond, W.A., Tilley, W.D., Horsfall, D.J.: Expression of extracellular matrix components versican, chondroitin sulfate, tenascin, and hyaluronan, and their association with disease outcome in node-negative breast cancer. Clinical Cancer Research 10(7), 2491–2498 (2004)

63. Hancox, R.A., Allen, M.D., Holliday, D.L., Edwards, D.R., Pennington, C.J., Guttery, D.S., Shaw, J.A., Walker, R.A., Pringle, J.H., Jones, J.L.: Tumourassociated tenascin-c isoforms promote breast cancer cell invasion and growth by matrix metalloproteinase-dependent and independent mechanisms. Breast Can-cer Research 11(2), 24 (2009)

64. Rojas, K., Baliu-Piqué, M., Manzano, A., Saiz-Ladera, C., García-Barberán, V., Cimas, F.J., Pérez-Segura, P., Pandiella, A., Győrffy, B., Ocana, A.: In silico transcriptomic mapping of integrins and immune activation in basal-like and her2+ breast cancer: Rojas et al. Cellular Oncology 44(3), 569–580 (2021)

65. Ragueneau, E., Gong, C., Sinquin, P., Sevilla, C., Beavers, D., Grentner, A., Griss, J., Hogue, G.F.J., Li, N.T., Matthews, L., May, B., Milacic, M., Mohammadi, H., Petryszak, R., Rothfels, K., Shamovsky, V., Stephan, R., Tiwari, K., Weiser, J., Wright, A., Gillespie, M., Wu, G., Stein, L., Hermjakob, H., D’Eustachio, P.: The reactome knowledgebase 2026. Nucleic Acids Research 54(D1), 673–681 (2026). doi:10.1093/nar/gkaf1223

66. Ashburner, M., Ball, C.A., Blake, J.A., Botstein, D., Butler, H., Cherry, J.M., Davis, A.P., Dolinski, K., Dwight, S.S., Eppig, J.T., et al.: Gene ontology: tool for the unification of biology. Nature Genetics 25(1), 25–29 (2000). doi:10.1038/75556

67. The Gene Ontology Consortium: The gene ontology knowledgebase in 2026. Nucleic Acids Research 54(D1), 1779–1792 (2026). doi:10.1093/nar/gkaf1292

68. Takeuchi, T., Adachi, Y., Ohtsuki, Y.: Skeletrophin, a novel ubiquitin ligase to the intracellular region of jagged-2, is aberrantly expressed in multiple myeloma. The American Journal of Pathology 166(6), 1817–1826 (2005)

69. Zhang, Y., Wang, T., Wu, S., Tang, L., Wang, J., Yang, J., Yao, S.: Notch signaling pathway: a new target for neuropathic pain therapy. Journal of Headache & Pain 24(1) (2023)

70. Nelson, T.S., Taylor, B.K.: Targeting spinal neuropeptide y1 receptor-expressing interneurons to alleviate chronic pain and itch. Progress in Neurobiology 196, 101894 (2021)

71. Mauti, O., Domanitskaya, E., Andermatt, I., Sadhu, R., Stoeckli, E.T.: Semaphorin6a acts as a gate keeper between the central and the peripheral nervous system. Neural Development 2(1), 28 (2007)

72. Hume, S., Dianov, G.L., Ramadan, K.: A unified model for the g1/s cell cycle transition. Nucleic Acids Research 48(22), 12483–12501 (2020)

73. Cang, Z., Nie, Q., Zhao, Y.: Supervised optimal transport. SIAM Journal on Applied Mathematics 82(5), 1851–1877 (2022)

74. Peyré, G.: Entropic approximation of wasserstein gradient flows. SIAM Journal on Imaging Sciences 8(4), 2323–2351 (2015)

75. Chizat, L., Peyré, G., Schmitzer, B., Vialard, F.-X.: Scaling algorithms for unbalanced optimal transport problems. Mathematics of Computation 87(314), 2563–2609 (2018)

76. Van den Berge, K., Roux de Bézieux, H., Street, K., Saelens, W., Cannoodt, R., Saeys, Y., Dudoit, S., Clement, L.: Trajectory-based differential expression analysis for single-cell sequencing data. Nature Communications 11(1), 1201 (2020)

77. Breiman, L.: Random forests. Machine Learning 45(1), 5–32 (2001)

78. Pedregosa, F., Varoquaux, G., Gramfort, A., Michel, V., Thirion, B., Grisel, O., Blondel, M., Prettenhofer, P., Weiss, R., Dubourg, V., et al.: Scikit-learn: Machine learning in python. the Journal of Machine Learning Research 12, 2825–2830 (2011)

79. Zhao, H., Yin, X., Wang, S., Geng, Z., Yu, W., Yu, H., Ning, S., Wang, L.: So3d: a comprehensive three-dimensional spatial omics resource for decoding tissue architecture in physiology and disease. Nucleic Acids Research 54(D1), 1281–1290 (2026)

80. Cable, D.M., Murray, E., Zou, L.S., Goeva, A., Macosko, E.Z., Chen, F., Irizarry, R.A.: Robust decomposition of cell type mixtures in spatial transcriptomics. Nature Biotechnology 40(4), 517–526 (2022)

81. Sathe, A., Grimes, S.M., Lau, B.T., Chen, J., Suarez, C., Huang, R.J., Poultsides, G., Ji, H.P.: Single-cell genomic characterization reveals the cellular reprogramming of the gastric tumor microenvironment. Clinical Cancer Research 26(11), 2640–2653 (2020)

82. Gao, R., Bai, S., Henderson, Y.C., Lin, Y., Schalck, A., Yan, Y., Kumar, T., Hu, M., Sei, E., Davis, A., et al.: Delineating copy number and clonal substructure in human tumors from single-cell transcriptomes. Nature Biotechnology 39(5), 599–608 (2021)

83. Aran, D., Looney, A.P., Liu, L., Wu, E., Fong, V., Hsu, A., Chak, S., Naikawadi, R.P., Wolters, P.J., Abate, A.R., et al.: Reference-based analysis of lung single-cell sequencing reveals a transitional profibrotic macrophage. Nature Immunology 20(2), 163–172 (2019)

84. Hao, Y., Hao, S., Andersen-Nissen, E., Mauck, W.M., Zheng, S., Butler, A., Lee, M.J., Wilk, A.J., Darby, C., Zager, M., et al.: Integrated analysis of multimodal single-cell data. Cell 184(13), 3573–3587 (2021)

85. An, M., Mehta, A., Min, B.H., Heo, Y.J., Wright, S.J., Parikh, M., Bi, L., Lee, H., Kim, T.J., Lee, S.-Y., et al.: Early immune remodeling steers clinical response to first-line chemoimmunotherapy in advanced gastric cancer. Cancer Discovery 14(5), 766–785 (2024)

86. Zhang, F., Zhang, Q., Shao, S., Li, X., Cheng, Y., Cao, X., Yu, X., Gao, Z.: Integrative multi-omics analysis identifies stromal-immune crosstalk as a determinant of immunotherapy efficacy and establishes a prognostic signature in gastric cancer. Computational Biology and Chemistry, 109095 (2026)

87. Peng, Q., Zhang, P., Liu, G., Lu, L.: Integrated single-cell and bulk rna sequencing analyses identify an immunotherapy nonresponse-related fibroblast signature in gastric cancer. Anti-Cancer Drugs 35(10), 952–968 (2024)

88. Zhang, H., You, Y., Peng, J., Du, Q., Liu, X.: The csf1+ tumor cell–spp1+ macrophage axis drives gastric cancer progression and immunotherapy resistance. Frontiers in Immunology 17, 1817573 (2026)

89. Russ, D.E., Cross, R.B.P., Li, L., Koch, S.C., Matson, K.J., Yadav, A., Alkaslasi, M.R., Lee, D.I., Le Pichon, C.E., Menon, V., et al.: A harmonized atlas of mouse spinal cord cell types and their spatial organization. Nature Communications 12(1), 5722 (2021)

90. Xie, B.M., Zhu, Y., Hu, Y., Kim, M., Liu, H.Y., Li, B., Rafat, M., Meltzer, S., Hwang, T.H., Cang, Z., Zhao, Y., Zhou, X.M.: ComFlow: an optimal transport framework for deciphering intra- and intercellular signaling landscapes in 2D and 3D tissue systems. Zenodo (2026). 10.5281/zenodo.13128213

91. Pardo, B., Spangler, A., Weber, L.M., Page, S.C., Hicks, S.C., Jaffe, A.E., Martinowich, K., Maynard, K.R., Collado-Torres, L.: spatialLIBD: an R/Bioconductor package to visualize spatially-resolved transcriptomics data. Springer (2022). http://research.libd.org/spatialLIBD/

