## Supplementary Information for "ComFlow: an optimal transport framework for deciphering intra- and intercellular signaling landscapes in 2D and 3D tissue systems"

Xie et al.

### 1 Supplementary Methods

Our three-dimensional (3D) reconstruction framework consists of three main steps: joint clustering, local mapping, and 3D alignment. First, joint clustering integrates spatial and gene expression information to identify cells/spots across different slices that belong to the same cluster. Next, during the local mapping step, one-to-one correspondences are established between cells/spots within the same cluster across slices. Finally, in the 3D alignment step, the spatial coordinates of cells/spots are updated based on the learned clustering and mapping information, enabling the reconstruction of a coherent 3D tissue structure.

#### S1 Joint clustering for the 3D reconstruction

Our joint clustering step can incorporate any spatial domain clustering method, such as STAligner.[1] STAligner represents spatial transcriptomics slices as graphs and integrates gene expression with local spatial context to learn spatially informed low-dimensional embeddings. It further employs triplet-based alignment across slices, encouraging cells/spots with similar molecular and spatial characteristics from different slices to be positioned close to one another in a shared embedding space, thereby facilitating consistent clustering across slices.

#### S2 Local mapping for the 3D reconstruction

Once shared clusters are identified across slices from the joint clustering, cluster-wise OT-based local alignment is performed. Specifically, for each pair of shared clusters (representing the same domain across each pair of slices), a mapping tool such as PASTE[2] can be employed to compute probabilistic couplings between spots and derive spot-to-spot mappings.

Given $H$ slices that have $M$ shared clusters identified from the initial clustering. let $(X^{h_m}, D^{h_m}, g^{h_m})$ represent the spots in the cluster $m$ of the slice $h$, where $X^{h_m} = [x_{ij}^{h_m}] \in \mathbb{N}^{p \times n^{h_m}}$ is a $p$ genes by $n^{h_m}$ spots transcript count matrix, $x_{ij}^{h_m}$ is the transcript count for gene $i$ in spot $j$, $D^{h_m} = [d_{ij}^{h_m}] \in \mathbb{R}_+^{n^{h_m} \times n^{h_m}}$ is a $n^{h_m}$ spots by $n^{h_m}$ spots spatial distance matrix, $d_{ij}^{h_m} = ||z_{.i}^{h_m} - z_{.j}^{h_m}||$ is the spatial distance between spots $i$ and $j$, $z_{.i}^{h_m}$ is the 2D coordinate of spot $i$, and $g^{h_m} = (g_1^{h_m}, \cdots, g_{n^{h_m}}^{h_m})$ is a weight vector that $g_i^{h_m} > 0$ is the weight of spot $i$.

For each shared cluster $m$ across all the slices, the transport cost is minimized as follows to find a mapping between slices:

$$
\begin{aligned}
\min_{\{\Pi^{h_m}\}} \quad & \sum_{h=1}^{H-1} F\Big(\Pi^{h_m};\, X^{h_m},\, D^{h_m},\, g^{h_m},\, X^{(h+1)_m},\, D^{(h+1)_m},\, g^{(h+1)_m},\, c,\, \alpha\Big) \\
\text{s.t.} \quad & \sum_{j=1}^{n^{(h+1)_m}} \pi_{ij}^{h_m} = g_i^{h_m} \quad {\scriptstyle \substack{i=1,\ldots,n^{h_m} \\ h=1,\ldots,H-1}}, \\
& \sum_{i=1}^{n^{h_m}} \pi_{ij}^{h_m} = g_j^{(h+1)_m} \quad {\scriptstyle \substack{j=1,\ldots,n^{(h+1)_m} \\ h=1,\ldots,H-1}}, \\
& \pi_{ij}^{h_m} \geq 0 \quad {\scriptstyle \substack{\forall\, i,j \\ h=1,\ldots,H-1}}.
\end{aligned}
\tag{1}
$$

where

$$
\begin{aligned}
& F\Big(\Pi^{h_m};\, X^{h_m},\, D^{h_m},\, g^{h_m},\, X^{(h+1)_m},\, D^{(h+1)_m},\, g^{(h+1)_m},\, c,\, \alpha\Big) \\
& \quad = (1-\alpha) \sum_{i,j} c(x_{.i}^{h_m}, x_{.j}^{(h+1)_m}) \pi_{ij} + \alpha \sum_{i,j,k,l} (d_{ik}^{h_m} - d_{jl}^{(h+1)_m})^2 \pi_{ij} \pi_{kl}.
\end{aligned}
\tag{2}
$$

If there is no prior information about the spots, uniform distributions $g_i^{h_m} = \frac{1}{n^{h_m}}$ and $g_j^{(h+1)_m} = \frac{1}{n^{(h+1)_m}}$ are assigned. $\Pi^{h_m} = [\pi_{ij}^{h_m}]$ is the transport plan between slices $h$ and $h+1$ in cluster $m$, $i, k$ refer to spots in slice $h$, $j, l$ refer to spots in slice $h+1$, $c$ is the expression cost function, and $\alpha \in [0, 1]$ is a weight.

The complete mapping (alignment) $\Pi$ between the two slices $h$ and $h+1$ is thus obtained by combining the transport plans (weights) across all clusters, with spots ordered according to their cluster labels:

$$\Pi^h = [\pi^h_{ij}] = \begin{bmatrix} \Pi^{h_1} & 0 & 0 & \cdots & 0 & \cdots & 0 \\ 0 & \Pi^{h_2} & 0 & \cdots & 0 & \cdots & 0 \\ 0 & 0 & \cdots & \Pi^{h_m} & \cdots & 0 & 0 \\ \vdots & \vdots & \cdots & \vdots & \cdots & \vdots & \vdots \\ 0 & 0 & 0 & \cdots & 0 & \cdots & \Pi^{h_M} \end{bmatrix}. \tag{3}$$

where $\Pi^{h_m} = [\pi^{h_m}_{ij}]$ is the transport plan (weight) between slices $h$ and $h+1$ in cluster $m$, and thus $\Pi^h$ can be seen as solving a series of PASTE models. By deriving shared clusters from an initial integration of all slices and assembling $\Pi$ from multiple small, cluster-wise problems (across all adjacent slice pairs), our local mapping is globally informed by the entire set of slices.

#### S3 3D alignment for the 3D reconstruction

To construct a 3D architecture from multiple spatial transcriptomics slices, we formulate the spatial coordinate transformation as an optimization problem. Each pair of adjacent slices is first projected into a common spatial coordinate system. A mutual nearest neighbor (MNN) graph is then constructed based on the projected spot coordinates to guide the optimization process. The goal is to determine transformation parameters for each slice (except the first) that yield a globally aligned 3D structure.

Specifically, for two consecutive slices $j-1$ and $j$, the transformation of slice $j$ is given by

$$\mathbf{S}'_j = \mathbf{R}_j \mathbf{M}_j \mathbf{S}_j + \mathbf{T}_j, \tag{4}$$

where

$$\mathbf{S}_j = \begin{pmatrix} x_1 & \cdots & x_{n_j} \\ y_1 & \cdots & y_{n_j} \end{pmatrix}$$

denotes the original coordinate matrix of slice $j$ with $n_j$ spots, and $\mathbf{S}'_j$ is the transformed coordinate matrix. $\mathbf{s}_{l_j}$ denote the spatial coordinate of spot $l_j$ in the slice $l$. The rotation matrix $\mathbf{R}_j$ is defined as

$$\mathbf{R}_j = \begin{pmatrix} \cos\theta_j & -\sin\theta_j \\ \sin\theta_j & \cos\theta_j \end{pmatrix},$$

where $\theta_j$ is the rotation angle of slice $j$. The mirroring matrix $\mathbf{M}_j$ is given by

$$\mathbf{M}_j = \begin{pmatrix} \text{flip}_j & 0 \\ 0 & 1 \end{pmatrix},$$

where $\text{flip}_j = -1$ indicates mirroring and $\text{flip}_j = 1$ otherwise. The translation matrix $\mathbf{T}_j$ is defined as

$$\mathbf{T}_j = \begin{pmatrix} \Delta x_1 & \cdots & \Delta x_{n_j} \\ \Delta y_1 & \cdots & \Delta y_{n_j} \end{pmatrix}.$$

The optimization seeks the optimal $\mathbf{R}_j$, $\mathbf{M}_j$, and $\mathbf{T}_j$ for each slice $j$ by maximizing the objective function:

$$\begin{aligned} F(\mathbf{R}, \mathbf{M}, \mathbf{T}; \mathbf{S}_j, \mathbf{S}_{j-1}) = {} & a \frac{1}{n_0} \sum_{l'_j \in O_j} \frac{1}{m_{l'_j}} \sum_{l_{j-1} \in \langle l'_j \rangle_k^{(j-1)}} \delta\big(\text{domain}(l_{j-1}), \text{domain}(l'_j)\big) + f\left(\frac{n_0}{n_j}\right) \\ & + b \frac{1}{n_0^1} \sum_{l'_j \in O_j^1} ||\mathbf{s}_{l^*_{j-1}}, \mathbf{s}_{l'_j}||. \end{aligned} \tag{5}$$

Here, $a$ and $b$ are coefficients controlling the contributions of domain (cluster) consistency and mapped spot-based spatial consistency, respectively. The optimization objective function is designed to maximize structural and domain-level consistency across slices by incorporating the following components:

**(i) Domain (cluster)-based spatial consistency.** An overlapping spot in the transformed slice $j$, denoted $l'_j$, is a spot whose Euclidean distance to its first mutual nearest neighbor in slice $j-1$ is below a predefined maximum distance. The set of such overlapping spots is denoted by $O_j$, with cardinality $n_0$. By default, the maximum distance is defined as the median Euclidean distance between spots in slice $j-1$ and their $2k$-th nearest neighbors within the same slice. The set $\langle l'_j \rangle_k^{(j-1)}$ represents the $k$ nearest neighbors of $l'_j$ in slice $j-1$ whose distances to $l'_j$ are below the maximum distance, and $m_{l'_j} = |\langle l'_j \rangle_k^{(j-1)}|$. The Kronecker delta function $\delta(x, y)$ evaluates whether $l'_j$ and its neighboring spots belong to the same domain (cluster).

**(ii) Mutual neighbor coverage.** $n_j$ denotes the total number of spots in slice $j$. The objective function penalizes configurations in which spots fail to identify any mutual neighbor within the distance threshold, thereby ensuring overall alignment completeness. The penalty term

$$f(x) = -(1-x)^p$$

encourages higher overlap between adjacent slices, where the parameter $p$ controls the penalty strength.

**(iii) Mapped spot-based spatial consistency.** For a spot $l_j$ in slice $j$, its corresponding mapped spot in slice $j-1$, according to the mapping $\Pi^{j-1}$, is defined as $l^*_{j-1} = \underset{l_{j-1}}{\arg\max}\, \pi^{j-1}_{l_{j-1} l_j}$, if such a mapped spot exists. The set of spots in slice $j$ that have corresponding mapped spots in slice $j-1$ according to $\Pi^{j-1}$, as defined in the Local Mapping section, is denoted by $O^1_j$, with cardinality $n^1_0 = |O^1_j|$.

We employ the differential evolution algorithm[3] to optimize the transformation matrices $\{\mathbf{R}, \mathbf{M}, \mathbf{T}\}$ by maximizing $F(\mathbf{R}, \mathbf{M}, \mathbf{T}; \mathbf{S}_j, \mathbf{S}_{j-1})$ for each pair of adjacent slices, thereby achieving globally consistent coordinate transformations across slices.

#### S4 Exact penalty for the ComFlow model

Equation (2) of the main text first maximizes the transported mass and then minimizes the transport cost plus the KL term. We give a sufficient condition on $\gamma$ for equation (9) of the main text to recover the same minimizers before entropic regularization.

Index ligand–spot pairs by $u$ and receptor–spot pairs by $v$. Let $\mathbf{a}, \mathbf{b}, \mathbf{q}$ be finite nonnegative vectors, let $\lambda \geq 0$, and assume that all finite costs are nonnegative. For $\lambda > 0$, assume $q_v = 0 \Rightarrow b_v = 0$ in both formulations.

Without loss of generality, we assume that all entries of $\mathbf{a}$ and $\mathbf{b}$ are strictly positive and that every row and column of the $r \times s$ cost matrix $\mathbf{C}$ contains at least one finite entry. Now we define the admissible edges and feasible plans by

$$E = \{(u, v) : C_{uv} < \infty\}, \quad \mathcal{P} = \{\mathbf{P} \geq 0 :\ \mathbf{P}\mathbf{1} \leq \mathbf{a},\ \mathbf{P}^\top \mathbf{1} \leq \mathbf{b},\ P_{uv} = 0 \text{ for } (u, v) \notin E\}.$$

We write $\mathbf{y} = \mathbf{P}^\top \mathbf{1}$ and define

$$M(\mathbf{P}) = \sum_{(u,v) \in E} P_{uv}, \quad M_* = \max_{\mathbf{P} \in \mathcal{P}} M(\mathbf{P}), \quad F(\mathbf{P}) = \sum_{(u,v) \in E} C_{uv} P_{uv} + \lambda \sum_v h_v(y_v).$$

If $\lambda > 0$, then $b_v > 0$ implies $q_v > 0$ for every $v$. We set $h_v(t) = t \log(t/q_v) - t + q_v$ for $t > 0$ and $h_v(0) = q_v$. If $\lambda = 0$, we omit the KL term. The residuals $\boldsymbol{\mu} = \mathbf{a} - \mathbf{P}\mathbf{1}$ and $\boldsymbol{\nu} = \mathbf{b} - \mathbf{P}^\top \mathbf{1}$ satisfy

$$D(\mathbf{P}) = \|\boldsymbol{\mu}\|_1 + \|\boldsymbol{\nu}\|_1 = \|\mathbf{a}\|_1 + \|\mathbf{b}\|_1 - 2M(\mathbf{P}).$$

Thus $D_* = \min_{\mathcal{P}} D = \|\mathbf{a}\|_1 + \|\mathbf{b}\|_1 - 2M_*$. For a finite-cost plan, the constraint $(\boldsymbol{\mu}, \boldsymbol{\nu}) \in \mathcal{B}$ in equation (2) of the main text is equivalent to $M(\mathbf{P}) = M_*$.

**Lemma S1** (Exact penalty)**.** *Set $d = \min\{r, s\}$. Let $C_{\min}$ and $C_{\max}$ denote the smallest and largest costs on $E$. For $\lambda > 0$, set $L = \max_{1 \leq v \leq s} \log(b_v/q_v)$. For $\lambda = 0$, set $L = 0$. If $\gamma \geq 0$ and*

$$2\gamma > B, \quad B = C_{\max} + (d-1)(C_{\max} - C_{\min}) + \lambda L,$$

*then minimizing $G_\gamma = F + \gamma D$ over $\mathcal{P}$ gives exactly the minimizers of $F$ over $\{\mathbf{P} \in \mathcal{P} : M(\mathbf{P}) = M_*\}$. The minimum values satisfy $L_\gamma = L_{\text{sOT}} + \gamma D_*$. In particular, $\gamma = \frac{1}{2} \max\{0, dC_{\max} + \lambda L\} + \tau$ suffices for any $\tau > 0$. When $\lambda > 0$, equality $2\gamma = B$ also suffices, so $\tau = 0$ is allowed.*

*Proof.* Both minima exist because $\mathcal{P}$ is nonempty and compact and $F$ is finite and continuous on $\mathcal{P}$. Let $\mathbf{P}$ minimize $G_\gamma$ over $\mathcal{P}$ and suppose, for a contradiction, that $M(\mathbf{P}) < M_*$.

A row $u$ is unsaturated if $\sum_v P_{uv} < a_u$, or equivalently $\mu_u > 0$, otherwise it is called saturated. Similarly for the definitions of unsaturated and saturated columns. Since $M(\mathbf{P}) < M_* \leq \min\{\|\mathbf{a}\|_1, \|\mathbf{b}\|_1\}$, we have

$$\textstyle\sum_u \mu_u = \|\mathbf{a}\|_1 - M(\mathbf{P}) > 0, \quad \sum_v \nu_v = \|\mathbf{b}\|_1 - M(\mathbf{P}) > 0.$$

Thus there is at least one unsaturated row and at least one unsaturated column.

Let $U_0 = \{u : \mu_u > 0\}$ be the set of unsaturated row indices. Consider a finite alternating sequence $(u_1, v_1, u_2, v_2, \ldots)$ of row and column indices with $u_1 \in U_0$. Consecutive indices must satisfy

$$(u_k, v_k) \in E, \quad P_{u_{k+1}, v_k} > 0.$$

Indices may repeat, and the sequence may end at a row or a column. A row or column index is *reachable* if some such sequence ends at that index. Let $R$ and $S$ denote the sets of reachable row and column indices, respectively. We allow the single-term sequence $(u_1)$, so $U_0 \subseteq R$.

An alternating sequence $(u_1, v_1, \ldots, u_K, v_K)$ satisfying the above conditions is an *augmenting path* if the last column is unsaturated ($\nu_{v_K} > 0$), the row indices $u_1, \ldots, u_K$ are pairwise distinct, and the column indices $v_1, \ldots, v_K$ are pairwise distinct.

We first prove that an augmenting path exists. We then alternately add and subtract $\delta > 0$ along this path to obtain a feasible plan $\widehat{\mathbf{P}}$ with $G_\gamma(\widehat{\mathbf{P}}) < G_\gamma(\mathbf{P})$, contradicting the optimality of $\mathbf{P}$.

**Step 1. Existence of an augmenting path.** The rule for appending a column depends only on $E$, whereas the rule for appending a row depends on which entries of $\mathbf{P}$ are positive. Although $R$ and $S$ depend on $\mathbf{P}$, we keep them fixed when considering other feasible plans. The following three observations relate reachability to the transported mass.

(i) *Rows in $R$ can send mass only to columns in $S$.* If $u \in R$ and $(u, v) \in E$, we can append $v$ to a sequence ending at $u$, so $v \in S$. Thus every feasible plan $\mathbf{Q}$ satisfies $Q_{uv} = 0$ whenever $u \in R$ and $v \notin S$.

(ii) *Under $\mathbf{P}$, rows outside $R$ send no mass to $S$.* If $v \in S$ and $P_{uv} > 0$, we can append $u$ to a sequence ending at $v$, so $u \in R$. Hence $P_{uv} = 0$ whenever $u \notin R$ and $v \in S$.

(iii) *Every row outside $R$ is saturated.* Every unsaturated row belongs to $U_0 \subseteq R$. A saturated row $u$ can also belong to $R$ if $P_{uv} > 0$ for some $v \in S$.

By (i), any feasible plan $\mathbf{Q}$ satisfies

$$M(\mathbf{Q}) = \sum_{u \notin R} \sum_v Q_{uv} + \sum_{u \in R} \sum_{v \in S} Q_{uv} \leq \sum_{u \notin R} a_u + \sum_{v \in S} b_v.$$

Taking the maximum over $\mathbf{Q}$ bounds $M_*$ by the same sum. For $\mathbf{P}$, the first sum equals the total supply outside $R$ by (iii), and the second counts all mass received in $S$ by (ii). Hence

$$M(\mathbf{P}) = \sum_{u \notin R} a_u + \sum_{v \in S} (b_v - \nu_v).$$

Subtracting $M(\mathbf{P})$ from the bound on $M_*$ yields

$$\sum_{v \in S} \nu_v \ \geq \ M_* - M(\mathbf{P}) > 0.$$

Thus some column in $S$ is unsaturated. By definition of $S$, an alternating sequence connects an unsaturated row to this column. If a row or column occurs twice, delete the intervening terms and the second occurrence. The first occurrence can take the place of the second without changing the endpoints or violating either rule. Repeating this procedure until no row or column occurs twice yields an augmenting path.

**Step 2. Increasing the transported mass.** Let $(u_1, v_1, \ldots, u_K, v_K)$ be an augmenting path. By definition, $K \leq \min\{r, s\} = d$. Since both endpoints are unsaturated, we can take

$$\delta = \min\Big(\{\mu_{u_1}, \nu_{v_K}\} \cup \{P_{u_{k+1}, v_k} : 1 \leq k < K\}\Big) > 0.$$

The second set is empty if $K = 1$. Leave all entries off the path unchanged and set

$$\widehat{P}_{u_k,v_k} = P_{u_k,v_k} + \delta \quad (1 \le k \le K), \qquad \widehat{P}_{u_{k+1},v_k} = P_{u_{k+1},v_k} - \delta \quad (1 \le k < K).$$

Each intermediate row and column gains and loses $\delta$. Only the sum in row $u_1$ and the sum in column $v_K$ increase, both by $\delta$. The choice of $\delta$ preserves nonnegativity and both endpoint constraints. Hence $\widehat{\mathbf{P}} \in \mathcal{P}$ and

$$M(\widehat{\mathbf{P}}) = M(\mathbf{P}) + \delta, \quad D(\widehat{\mathbf{P}}) = D(\mathbf{P}) - 2\delta.$$

**Step 3. Contradiction to optimality.** There are $K$ additions and $K - 1$ subtractions. The transport cost therefore increases by at most

$$\delta\big[KC_{\max} - (K-1)C_{\min}\big] \le \delta\big[C_{\max} + (d-1)(C_{\max} - C_{\min})\big].$$

For $\lambda > 0$, only the KL term for column $v = v_K$ can change. Write $z = y_v$. Since $q_v > 0$ and $z + \delta \le b_v$,

$$h_v(z+\delta) - h_v(z) = \int_z^{z+\delta} \log(t/q_v)\,dt < \delta \log(b_v/q_v) \le \delta L.$$

The first inequality is strict because the logarithm is strictly increasing. Combining the bounds gives

$$G_\gamma(\widehat{\mathbf{P}}) - G_\gamma(\mathbf{P}) \le \delta(B - 2\gamma),$$

with strict inequality when $\lambda > 0$. Thus $G_\gamma(\widehat{\mathbf{P}}) < G_\gamma(\mathbf{P})$ if $2\gamma > B$, or if $2\gamma = B$ and $\lambda > 0$. This contradicts the optimality of $\mathbf{P}$.

Every minimizer of $G_\gamma$ therefore transports $M_*$. All plans transporting $M_*$ incur the same penalty $\gamma D_*$, so the two formulations have the same minimizers and $L_\gamma = L_{\mathrm{sOT}} + \gamma D_*$. The simpler bound follows from $C_{\min} \ge 0$. $\square$

### 2 Supplementary Results

#### S1 3D reconstruction complementary metrics quantify spatial alignment accuracy

We evaluated 3D reconstruction performance using two complementary metrics: the Adjusted Rand Index (ARI) and spatial domain-wise alignment accuracy.[4] We benchmarked our in-house 3D reconstruction method against existing state-of-the-art approaches using 17 tissue slices from human dorsolateral prefrontal cortex (DLPFC) and mouse hypothalamus (mHypo) datasets generated using two spatial transcriptomics platforms, 10x Visium and MERFISH, respectively. Reconstruction performance was evaluated on the basis of the updated spatial coordinates inferred by each method.

ARI quantifies agreement between two clusterings by measuring the consistency of pairwise cluster assignments. For each pair of adjacent slices, each point in the second slice was matched to its nearest point in the first slice according to Euclidean distance in the reconstructed coordinate space. ARI was then calculated between the spatial-domain or cell-type labels of the matched points. ARI ranges from $-1$ to 1, with 1 indicating perfect agreement, 0 indicating agreement expected under random assignment and negative values indicating agreement below that expected by chance.

Spatial domain-wise alignment accuracy provides a complementary measure based on the expectation that correctly aligned points across consecutive slices should preferentially share the same spatial-domain or cell-type annotation. For each pair of consecutive slices, each point in the first slice was matched to its nearest point in the second slice according to Euclidean distance in the reconstructed coordinate space. Alignment accuracy was calculated as the proportion of points whose matched counterparts shared the same spatial-domain or cell-type annotation. Thus, the two metrics evaluate correspondence in opposite directions while quantifying the extent to which reconstructed spatial alignment preserves biologically consistent tissue organization.

#### S2 3D reconstruction benchmark datasets span spatial technologies, tissue types and inter-slice distances

The human DLPFC dataset, generated using 10x Visium, comprises 12 manually annotated tissue sections from three samples, with annotations corresponding to cortical layers 1–6 and white matter (WM).[5] Each sample contains four consecutive sections (A–D). Within each sample, the first (A–B) and last (C–D) pairs are separated by 10 $\mu$m, whereas the intermediate pair (B–C) is separated by 300 $\mu$m. Individual sections contain 3,431–4,788 spots, with 33,538 genes detected across the dataset.

The mHypo MERFISH dataset comprises five consecutive, manually annotated sections corresponding to Bregma positions $-0.04$, $-0.09$, $-0.14$, $-0.19$ and $-0.24$ mm, containing 5,488, 5,557, 5,926, 5,803 and 5,543 cells, respectively.[6] Expression was measured for a common panel of 155 genes. Cells were annotated into eight anatomical structures: third ventricle (V3), bed nuclei of the stria terminalis (BST), columns of the fornix (fx), medial preoptic area (MPA), medial preoptic nucleus (MPN), periventricular hypothalamic nucleus (PV), paraventricular hypothalamic nucleus (PVH) and paraventricular nucleus of the thalamus (PVT). Together, these datasets enabled evaluation across species, tissue architectures, spatial transcriptomics technologies and inter-slice distances.

#### S3 Our 3D reconstruction achieves consistently higher alignment accuracy across datasets

Our in-house 3D reconstruction method consistently outperformed the evaluated state-of-the-art methods across both metrics and datasets, achieving the highest mean ARI and spatial domain-wise alignment accuracy for both human DLPFC (Supplementary Fig. 7a) and mHypo (Supplementary Fig. 7b). By contrast, the relative performance of existing methods varied between evaluation metrics. In the DLPFC dataset, for example, CAST[7] ranked second by ARI, followed by PASTE2,[8] moscot,[9] PASTE, STalign[10] and Spateo,[11] but ranked only sixth by spatial domain-wise alignment accuracy. For spatial domain-wise alignment accuracy, our method was followed by PASTE2, moscot, PASTE, Spateo, CAST and STalign.

These results indicate that, although individual existing methods performed well according to specific metrics, our 3D reconstruction method provided consistently high alignment accuracy across complementary measures of spatial correspondence.

#### S4 Our 3D reconstruction remains robust across large inter-slice distances

The performance advantage of our method was particularly pronounced for tissue sections separated by larger spatial distances. DLPFC sections 151508 and 151509, for example, are separated by 300 $\mu$m. Despite this separation, our method achieved both ARI and spatial domain-wise alignment accuracy above 0.65, whereas all other evaluated methods achieved values below 0.40 for both metrics. Consistent preservation of spatial-domain organization was also apparent in 3D visualizations of the reconstructed DLPFC and mHypo tissues.

Together, these results demonstrate that our 3D reconstruction method robustly preserves spatial-domain correspondence across species and tissue types, across both closely spaced (10 $\mu$m) and more distantly separated (300 $\mu$m) tissue sections, and across complementary directional measures of alignment quality. In particular, its performance on more widely separated sections suggests that the method can recover biologically consistent spatial correspondence even when adjacent tissue sections exhibit substantial spatial separation.

### 3 Supplementary Figures

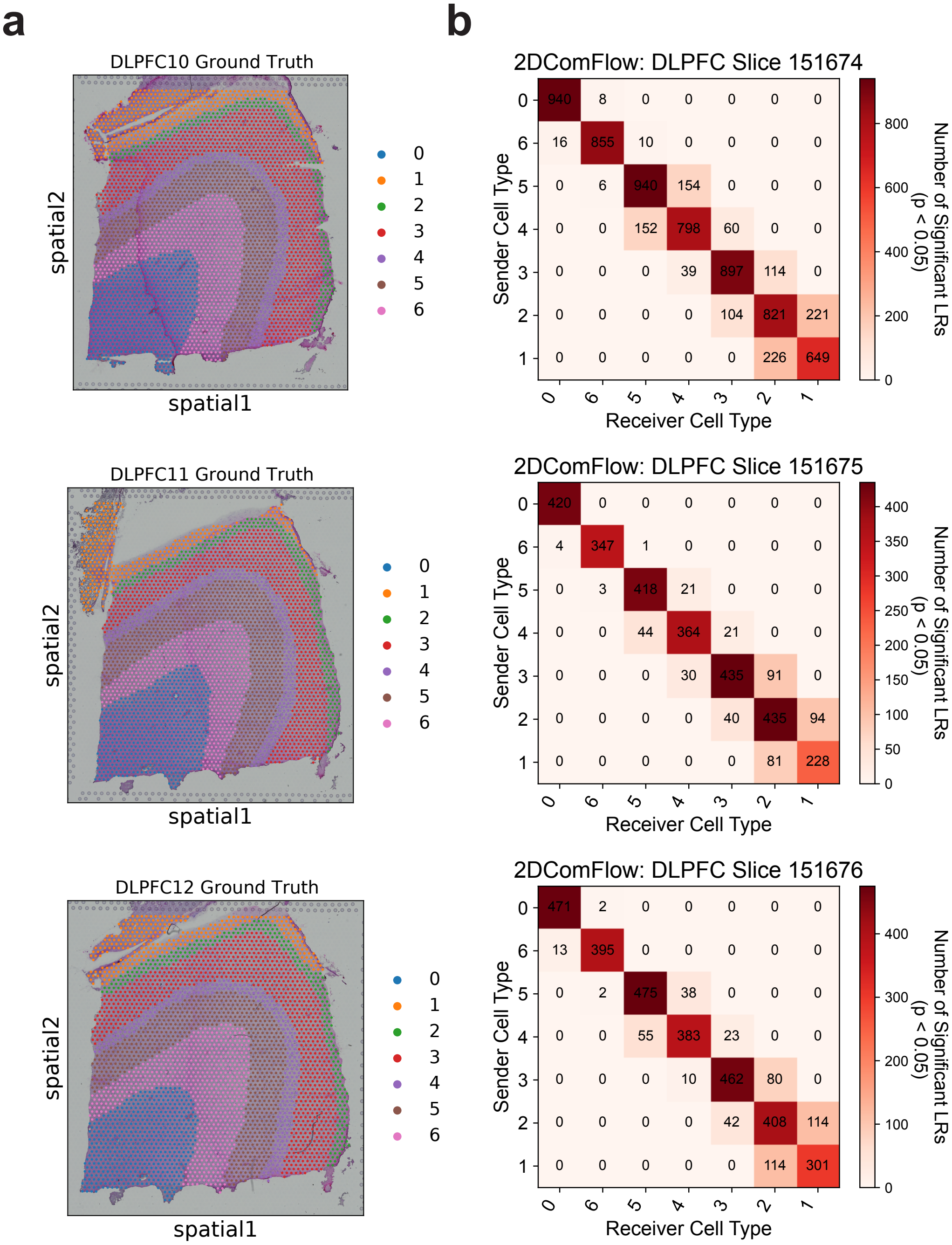

Figure S1: **2DComFlow reveals layer-specific ligand-receptor signaling in the human dorsolateral prefrontal cortex (DLPFC).** **a**, Spatial distribution of ground-truth cortical layer and white matter annotations in three DLPFC tissue sections (151674-151676). **b**, Heatmaps showing the number of significant ligand-receptor (LR) interactions ($P < 0.05$) identified by 2DComFlow within and between cortical layers and white matter in each section. Rows and columns represent sender and receiver spatial domains, respectively. Color intensity indicates the number of significant LR interactions.

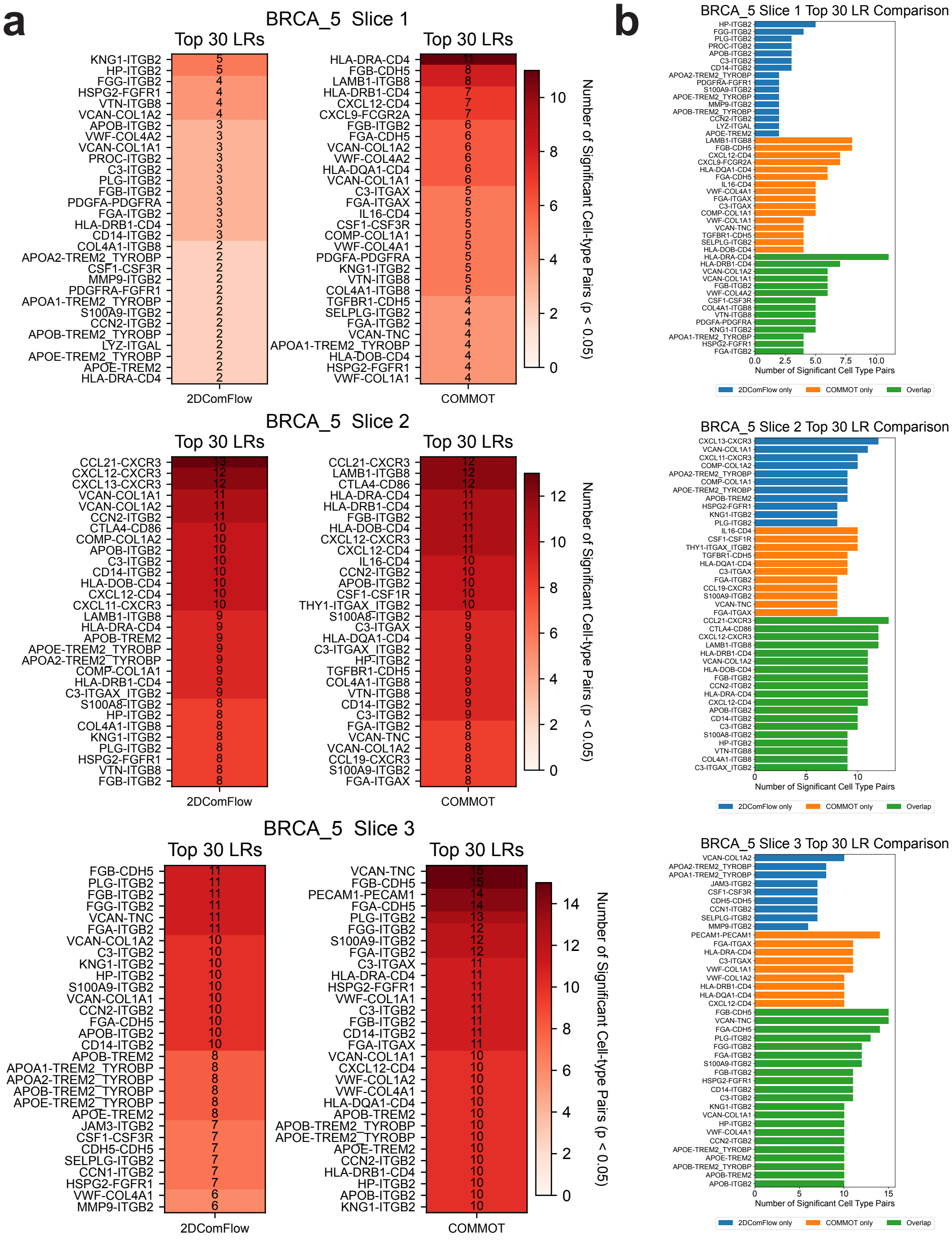

Figure S2: **Comparison of LR signaling signatures identified by 2DComFlow and COMMOT in BRCA_5.** **a**, Top 30 LR pairs identified by each method in three BRCA_5 tissue sections (slices 1-3), ranked by the number of significant sender-receiver cell type pairs ($P < 0.05$). Color intensity and numerical values indicate the number of significant cell type pairs for each LR pair. **b**, Comparison of the top 30 LR pairs between the two methods in each section. Blue and orange indicate LR pairs unique to the top 30 rankings of 2DComFlow and COMMOT, respectively, and green indicates LR pairs shared by both rankings.

**a**

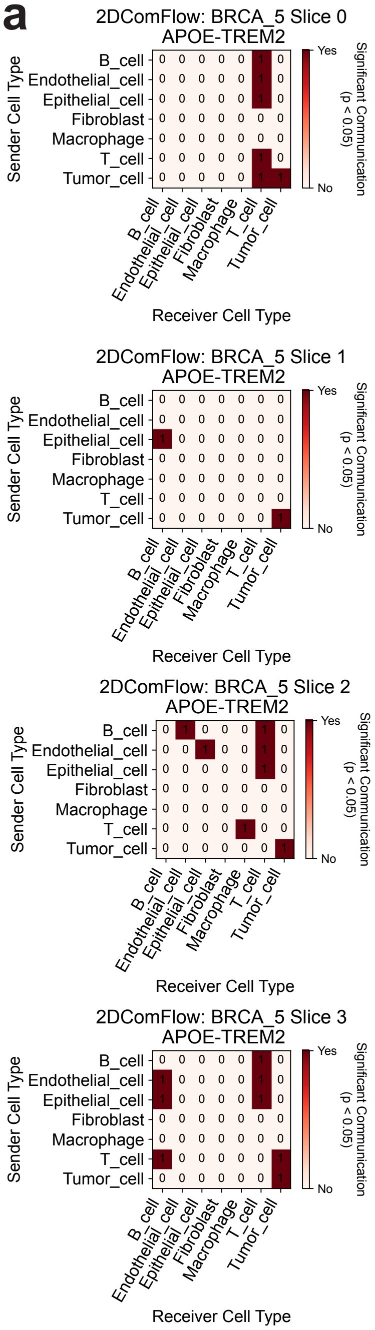

**b**

**BRCA_5 Slice 0: Top 5 DEGs**
**2DComFlow: Significant APOE -TREM2**

| names | scores | logfoldchanges | pvals | pvals_adj |
| --- | --- | --- | --- | --- |
| TREM2 | 22.885 | 2.987 | 6.550e-116 | 2.620e-112 |
| FOS | 18.769 | 2.107 | 1.360e-78 | 2.720e-75 |
| ORM1 | 14.632 | 1.534 | 1.765e-48 | 4.413e-46 |
| APOC2 | 13.936 | 0.746 | 3.807e-44 | 8.014e-42 |
| HP | 13.834 | 1.114 | 1.582e-43 | 3.014e-41 |

**BRCA_5 Slice 1: Top 5 DEGs**
**2DComFlow: Significant APOE -TREM2**

| names | scores | logfoldchanges | pvals | pvals_adj |
| --- | --- | --- | --- | --- |
| TREM2 | 20.517 | 3.578 | 1.512e-93 | 6.049e-90 |
| FOS | 15.390 | 2.151 | 1.921e-53 | 6.987e-51 |
| ORM1 | 12.873 | 1.693 | 6.357e-38 | 1.413e-35 |
| CES1 | 12.401 | 1.484 | 2.569e-35 | 5.096e-33 |
| HP | 12.398 | 1.242 | 2.675e-35 | 5.096e-33 |

**BRCA_5 Slice 2: Top 5 DEGs**
**2DComFlow: Significant APOE -TREM2**

| names | scores | logfoldchanges | pvals | pvals_adj |
| --- | --- | --- | --- | --- |
| TREM2 | 24.423 | 2.980 | 9.855e-132 | 3.942e-128 |
| FOS | 18.668 | 1.921 | 8.942e-78 | 1.788e-74 |
| NNMT | 11.977 | 1.000 | 4.688e-33 | 1.103e-30 |
| CXCL12 | 11.762 | 1.028 | 6.143e-32 | 1.365e-29 |
| CFH | 11.550 | 0.953 | 7.350e-31 | 1.470e-28 |

**BRCA_5 Slice 3: Top 5 DEGs**
**2DComFlow: Significant APOE -TREM2**

| names | scores | logfoldchanges | pvals | pvals_adj |
| --- | --- | --- | --- | --- |
| TREM2 | 17.175 | 3.645 | 4.070e-66 | 1.628e-62 |
| FOS | 15.392 | 2.647 | 1.864e-53 | 3.728e-50 |
| ORM1 | 12.106 | 2.092 | 9.790e-34 | 2.061e-31 |
| HP | 11.513 | 1.685 | 1.133e-30 | 2.265e-28 |
| CES1 | 11.213 | 1.655 | 3.524e-29 | 6.129e-27 |

Figure S3: ***TREM2* is the top-ranked differentially expressed gene in receiver spots involved in *APOE-TREM2* signaling in BRCA_5.** **a,** Significant *APOE-TREM2* interactions between sender-receiver cell-type pairs identified by 2DComFlow in four BRCA_5 tissue sections (slices 0-3). Rows and columns represent the annotated cell types of sender and receiver spots, respectively. Values of 1 and 0 indicate significant ($P < 0.05$) and non-significant interactions, respectively. **b,** Top five differentially expressed genes in receiver spots that (i) are annotated as receiver cell types involved in significant *APOE-TREM2* interactions and (ii) receive positive inferred *APOE-TREM2* intercellular signaling from the corresponding sender spots. *TREM2* is consistently ranked first across all four sections.

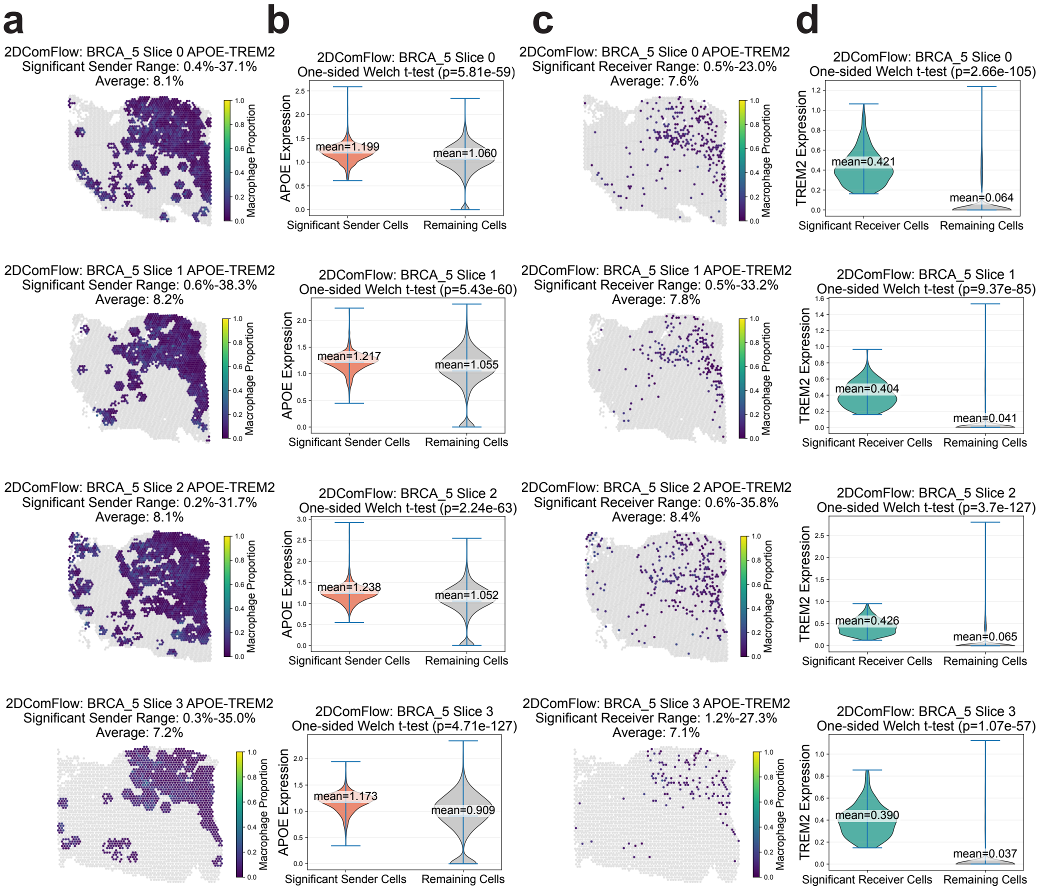

Figure S4: **Inferred macrophage composition of sender and receiver spots involved in significant *APOE-TREM2* signaling in BRCA_5.** **a,** Estimated macrophage proportions in sender spots involved in significant *APOE-TREM2* interactions across four BRCA_5 tissue sections (slices 0-3). **b,** Comparison of *APOE* expression between significant sender spots and all remaining spots. **c,** Estimated macrophage proportions in receiver spots involved in significant *APOE-TREM2* interactions. **d,** Comparison of *TREM2* expression between significant receiver spots and all remaining spots. In **a** and **c**, the range and mean of estimated macrophage proportions are indicated above each plot. In **b** and **d**, $P$ values were calculated using one-sided Welch's $t$-tests to assess whether mean gene expression was higher in significant sender and receiver spots, respectively.

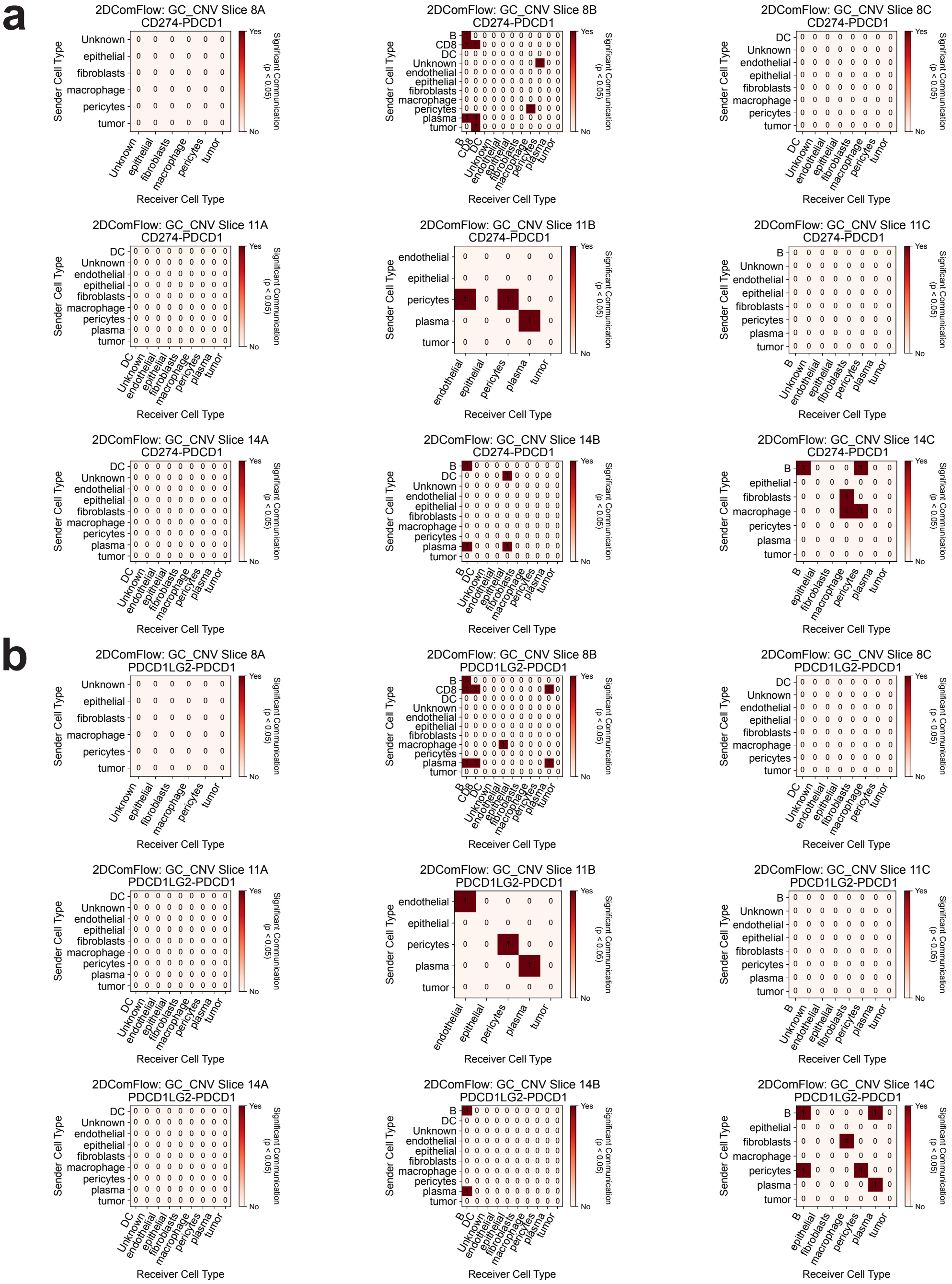

Figure S5: **2DComFlow reveals sustained PD-1 checkpoint signaling following nivolumab treatment in the immunotherapy responder but not in non-responders.** **a**, Cell type-specific *CD274-PDCD1* signaling identified by 2DComFlow across three tissue sections (A, B and C) from each patient, including the immunotherapy responder (P14) and two non-responders (P8 and P11). **b**, Cell type-specific *PDCD1LG2-PDCD1* signaling in the same tissue sections. In both panels, rows and columns represent sender and receiver cell types, respectively. Values of 1 and 0 indicate significant ($P < 0.05$) and non-significant interactions, respectively.

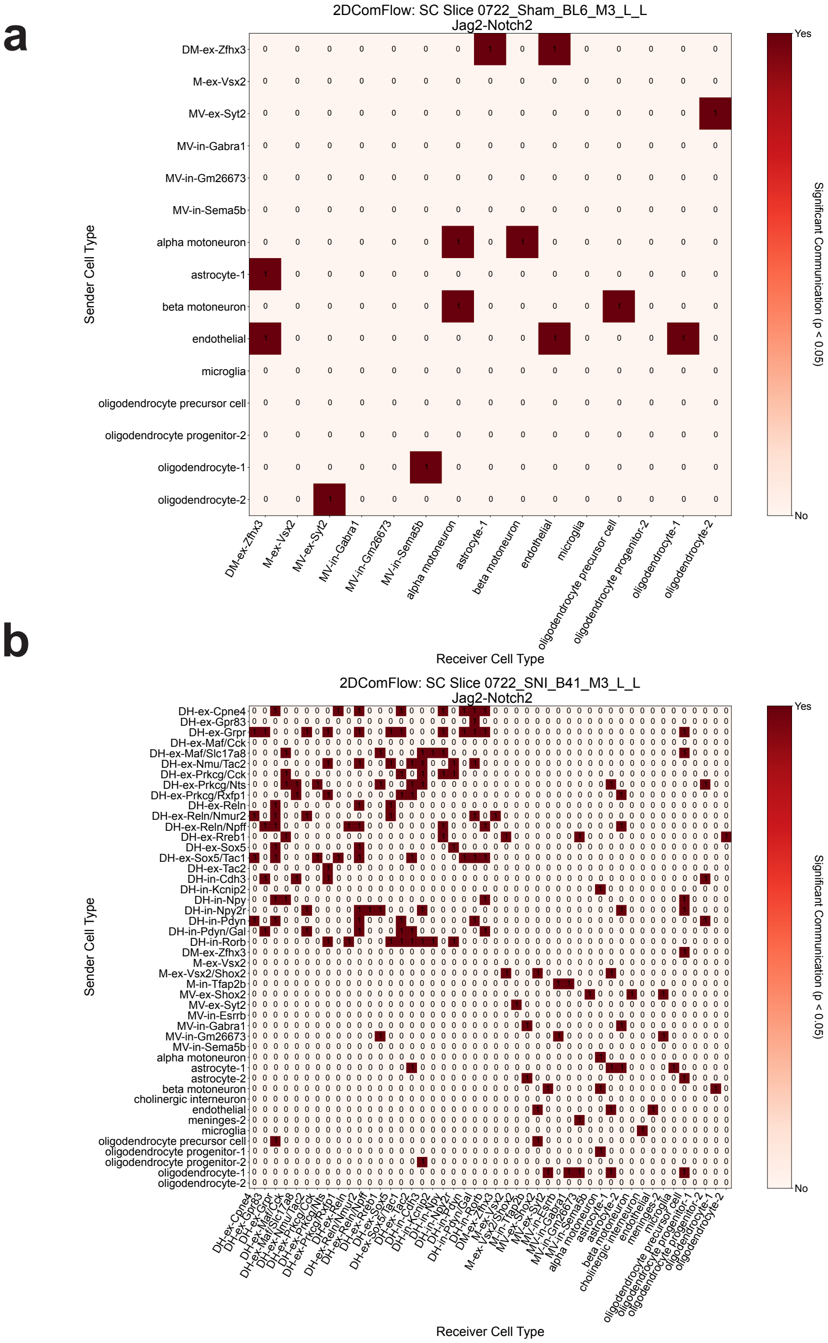

Figure S6: **2DComFlow identifies a higher proportion of cell type pairs with significant *Jag2-Notch2* signaling in the SNI sample than in the sham sample.** **a**, Cell type-specific *Jag2-Notch2* signaling identified by 2DComFlow in the sham spinal cord sample. **b**, Cell type-specific *Jag2-Notch2* signaling in the spared nerve injury (SNI) spinal cord sample. In both panels, rows and columns represent sender and receiver cell types, respectively. Values of 1 and 0 indicate significant ($P < 0.05$) and non-significant interactions, respectively.

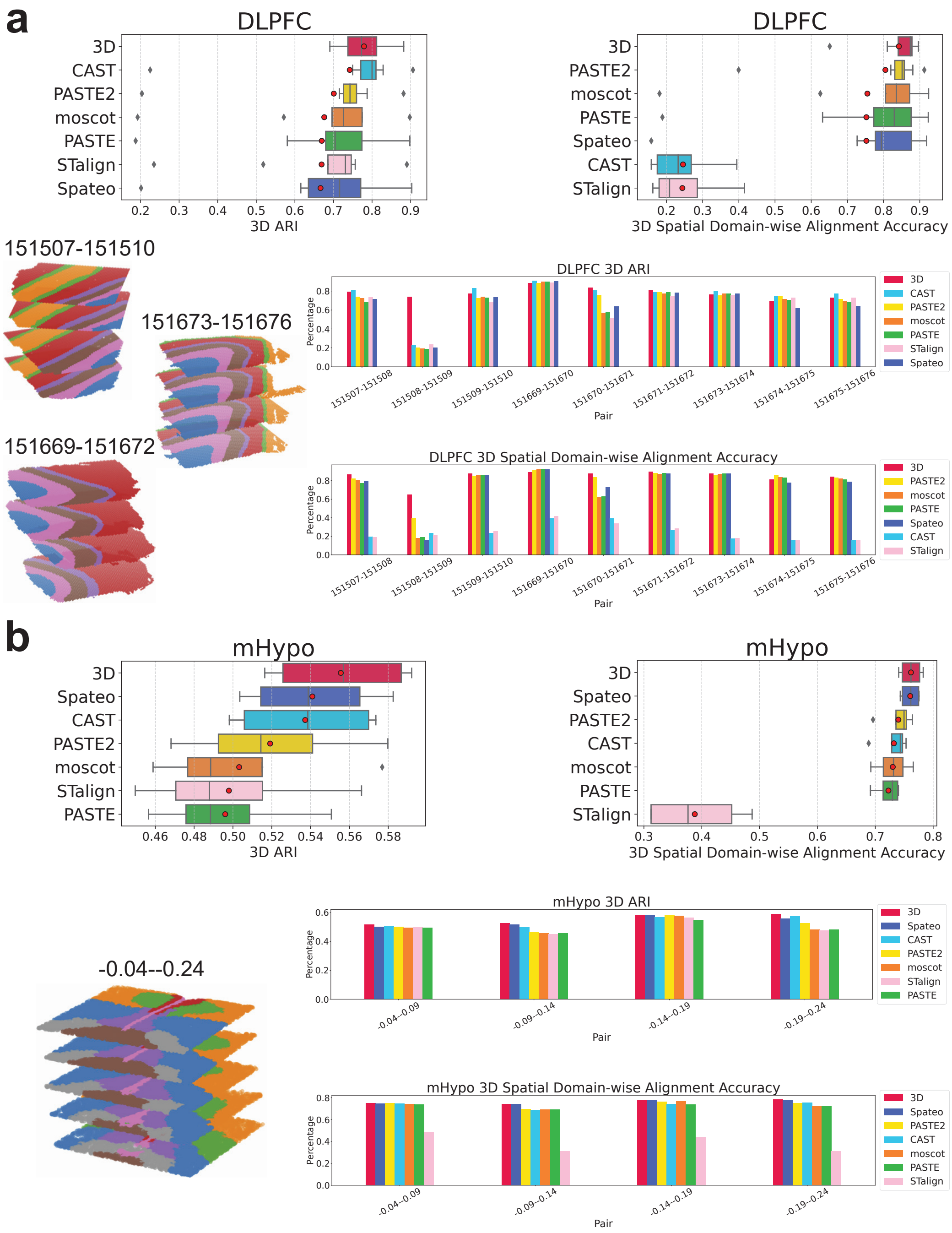

Figure S7: **Benchmarking 3D tissue reconstruction accuracy across spatial transcriptomics datasets.** **a**, Reconstruction performance in the human dorsolateral prefrontal cortex (DLPFC) dataset. Top, boxplots of the adjusted Rand index (ARI) and spatial domain-wise alignment accuracy across nine adjacent section pairs for our 3D reconstruction method and six existing methods. Bottom left, 3D reconstructions of three DLPFC samples generated by our method. Bottom right, ARI and spatial domain-wise alignment accuracy for individual section pairs across methods. **b**, Reconstruction performance in the mouse hypothalamus (mHypo) dataset. Top, boxplots of ARI and spatial domain-wise alignment accuracy across four adjacent section pairs. Bottom left, 3D reconstruction of the mHypo tissue generated by our method. Bottom right, ARI and spatial domain-wise alignment accuracy for individual section pairs across methods. Both metrics were calculated using the reconstructed spatial coordinates. Methods are ordered by decreasing mean score for each metric.

### References

[1] Zhou, X., Dong, K., Zhang, S.: Integrating spatial transcriptomics data across different conditions, technologies and developmental stages. Nature Computational Science **3**(10), 894–906 (2023). doi:10.1038/s43588-023-00528-w

[2] Zeira, R., Land, M., Strzalkowski, A., Raphael, B.J.: Alignment and integration of spatial transcriptomics data. Nature Methods **19**(5), 567–575 (2022)

[3] Storn, R., Price, K.: Differential evolution–a simple and efficient heuristic for global optimization over continuous spaces. Journal of global optimization **11**(4), 341–359 (1997)

[4] Hu, Y., Xie, M., Li, Y., Rao, M., Shen, W., Luo, C., Qin, H., Baek, J., Zhou, X.M.: Benchmarking clustering, alignment, and integration methods for spatial transcriptomics. Genome Biology **25**(1), 212 (2024)

[5] Maynard, K.R., Collado-Torres, L., Weber, L.M., Uytingco, C., Barry, B.K., Williams, S.R., Catallini, J.L., Tran, M.N., Besich, Z., Tippani, M., *et al.*: Transcriptome-scale spatial gene expression in the human dorsolateral prefrontal cortex. Nature neuroscience **24**(3), 425–436 (2021)

[6] Li, Z., Zhou, X.: Bass: multi-scale and multi-sample analysis enables accurate cell type clustering and spatial domain detection in spatial transcriptomic studies. Genome Biology **23**(1), 168 (2022). doi:10.1186/s13059-022-02734-7

[7] Tang, Z., Luo, S., Zeng, H., Huang, J., Sui, X., Wu, M., Wang, X.: Search and match across spatial omics samples at single-cell resolution. Nature methods **21**(10), 1818–1829 (2024)

[8] Liu, X., Zeira, R., Raphael, B.J.: Partial alignment of multislice spatially resolved transcriptomics data. Genome Research **33**(7), 1124–1132 (2023)

[9] Klein, D., Palla, G., Lange, M., Klein, M., Piran, Z., Gander, M., Meng-Papaxanthos, L., Sterr, M., Saber, L., Jing, C., *et al.*: Mapping cells through time and space with moscot. Nature **638**(8052), 1065–1075 (2025)

[10] Clifton, K., Anant, M., Aihara, G., Atta, L., Aimiuwu, O.K., Kebschull, J.M., Miller, M.I., Tward, D., Fan, J.: Stalign: Alignment of spatial transcriptomics data using diffeomorphic metric mapping. Nature communications **14**(1), 8123 (2023)

[11] Qiu, X., Zhu, D.Y., Lu, Y., Yao, J., Jing, Z., Min, K.H., Cheng, M., Pan, H., Zuo, L., King, S., *et al.*: Spatiotemporal modeling of molecular holograms. Cell **187**(26), 7351–7373 (2024)
